# Evidence-based reconstruction of cells and tissue domains from Visium HD resolves a tumour-specific signalling niche

**DOI:** 10.64898/2026.12.12.773614

**Authors:** Saiful Islam

**Author notes:** Corresponding author: Saiful Islam.

## Abstract

**Background:** Visium HD measures expression in 2 µm bins, but cells rebuilt from them capture only a few hundred genes. How to rebuild and pool cells before inferring transcription factor (TF) activity, tissue domains or cell–cell communication is usually left to untested defaults.

**Methods:** We developed hdbench, an open framework for whole Visium HD slides. It rebuilds cells from bins and pools them into spatial or expression-aware (SuperSpot) metaspots. It then scores each configuration against orthogonal references: pathology, immunofluorescence, CODEX and 7,052 hand-drawn nuclei. Read thinning isolates the effect of sequencing depth, and spatial-block bootstrap and permutation tests measure uncertainty. The benchmark spans five slides from three tissues and two laboratories, with a matched normal colon as control.

**Results:** Pooling improved tissue-region prediction on every slide (+3 to +9 percentage points (pp) of balanced accuracy) and agreement with protein (PAX5–CD20, ρ 0.35 to 0.43; CDX2–pan-cytokeratin, ρ 0.43 to 0.55). Its cost in cell-type resolution scaled with depth: read thinning roughly halved the cost of γ = 5 pooling (−8.6 to −3.7 pp in P5; −5.9 to −3.0 pp in P2).

Expression-aware metaspots beat spatial pooling in 35 of 36 colorectal comparisons and raised BANKSY agreement with the pathologist from an NMI (normalised mutual information) of 0.63 to 0.76. For cell reconstruction, a StarDist threshold of 0.1–0.3 matched hand-drawn nuclei better than the Bin2cell default (F1 0.61 vs 0.49), and expanding StarDist nuclei by 4 µm gave the most informative cells. Using a matched normal colon as control, hdbench resolved a tumour-specific SPP1→CD44 signal at the tumour edge (permutation p ≤ 0.04).

**Conclusions:** hdbench turns Visium HD processing choices into reference-backed decisions: expression-aware metaspots with pooling matched to sequencing depth, a StarDist threshold of 0.1–0.3 and 4 µm nuclear expansion give the most faithful cells, domains and signalling maps, and new methods can be tested against the same references.

## 1. Introduction

Visium HD measures whole-transcriptome expression on a continuous grid of 2 µm bins, usually smaller than a single cell [1, 2]. This resolution promises cell-level maps of entire tissue sections. In practice, each 2 µm bin holds very few transcripts; consequently, bins must be aggregated before most analyses. The simplest approach, provided by default in Space Ranger, sums them into fixed 8 µm or 16 µm squares [1]. These squares ignore cell boundaries. A single square often contains fractions of several neighbouring cells, so its profile mixes signals from different cell types [2, 3]. For this reason, bin-level analyses, such as those of the colorectal atlas, generally rely on deconvolution to assign cell types [1, 4]. To avoid this mixing, analysts increasingly rebuild cells from bins. Bin2cell [2] and ENACT [3] segment nuclei in the H&E image with StarDist [5], expand them, and assign bins to the resulting cells. Several recent studies compare such reconstruction strategies [6–10], and agree that nuclear expansion recovers more RNA, whereas no setting gives true single-cell profiles.

Even after reconstruction, a cell captures only 150 to 600 genes (Fig. 2c). Many downstream questions, such as transcription factor (TF) activity [11, 12], tissue domains [13, 14] and ligand–receptor signalling [15, 16], need more signal than one cell provides. An intuitive way to address this is to pool neighbouring cells. Plain spatial pooling averages over fixed neighbourhoods [1, 13], while expression-aware methods merge cells that are both close and similar [17]. Metacell methods do this for dissociated single-cell data [18–20], and SuperSpot extends the idea to spatial data by building metaspots on a graph that weighs distance and expression [17]. Pooling trades resolution for signal. Too little pooling leaves TF, domain and ligand–receptor estimates dominated by sampling noise. Too much pooling averages across cell-type boundaries. It can then erase the cell-scale structure, such as tumour–stroma interfaces, that motivates a near-single-cell platform in the first place. Because the number of transcripts captured per cell varies with tissue, fixation, probe design and sequencing depth, no single pooling level is likely to suit every dataset. Yet this level is usually chosen ad hoc, most often the default 8 µm bin [1], and rarely reported as an analytical decision. Consequently, the same slide can support different biological conclusions depending on a preprocessing choice that has never been benchmarked.

The current literature does not yet support an evidence-based choice. Existing Visium HD benchmarks evaluate cell reconstruction itself, typically against nucleus masks or matched platforms [6–10], rather than the downstream readouts on which biological interpretation depends. In addition, most evaluations rely on RNA-derived labels, such as deconvolution of the same data [4]. Because such labels are not independent of the measurements, they may bias comparisons in favour of the methods under evaluation. Spatial domain and cell–cell communication methods have been benchmarked [14, 21, 22], but neither at the cell and metaspot resolution of Visium HD nor against orthogonal protein or histopathological references.

In this study, we address a question that precedes almost every Visium HD analysis: to what extent should reconstructed cells be aggregated before inferring TF activity, tissue domains and ligand–receptor signalling, and at what cost to cellular resolution? To this end, we developed hdbench, a scalable whole-slide framework that systematically crosses four cell-reconstruction strategies with three levels of pooling and three classes of downstream readout. Applying it to five whole slides spanning three tissues and two laboratories [1, 23], we evaluated every configuration against orthogonal references (pathology, protein and manual segmentation): expert pathologist annotation [24], same-section immunofluorescence (IF), adjacent-section CODEX and manually segmented nuclei [23]. We find that the cost of pooling scales with sequencing depth, establish this relationship directly by down-sampling reads within individual slides, and distil it into a quantitative, depth-aware guideline. We further show that, in colorectal cancer, expression-aware metaspots outperform purely spatial pooling, and that they enhance an independent domain-detection method, BANKSY [13], and resolve a tumour-specific SPP1→CD44 interaction at the colorectal tumour–stroma interface [25].

## 2. Materials and methods

### 2.1 Datasets and orthogonal references

We analysed six whole Visium HD slides (Table S1): five were benchmarked, and normal colon from patient P5 served as a matched control. Three formalin-fixed colorectal cancers (CRC; patients P1, P2 and P5) and normal colon from patient P5 come from the 10x Genomics colorectal atlas [1]. For P2, we used the published pathologist annotation of tumour, non-neoplastic epithelium, connective tissue, smooth muscle and vessels [24]. For all CRC slides, we used 10x’s RCTD cell-type calls [4] and Chromium Flex single-cell RNA sequencing (scRNA) data from the same tumours [1]. The fresh-frozen human tonsil has IF on the same section (CD20, CD45, αSMA, DAPI). The SPATCH colon adenocarcinoma comes from an independent laboratory [23] and has 16-plex CODEX on the adjacent section, registered to the H&E image by the authors, and 7,052 hand-drawn nuclei in five 500 µm fields.

### 2.2 Whole-slide processing with hdbench

hdbench reads the 2 µm Space Ranger output in overlapping 1.2 mm tiles, so that peak memory stays below 16 GB per tile regardless of slide size. All tiles share one slide-wide image normalisation for StarDist, and each tile keeps only cells whose centre lies in its core, so stitched slides contain no duplicate or missing cells. Domains and ligand–receptor scores are computed only after stitching, so that they use whole-slide context.

### 2.3 Cell reconstruction

We compared four strategies. (i) An 8 µm grid sums 2 µm bins in fixed squares. (ii) Bin2cell [2] labels nuclei with the StarDist H&E model [5], expands labels and rescues bins with a gene-expression StarDist pass. (iii) ENACT [3] assigns 2 µm bins to StarDist nuclei, splitting bins shared by several nuclei in proportion to overlap area. (iv) ENACT +4 µm applies the same rule after a 4 µm nuclear expansion. All strategies used the H&E image at 0.5 µm per pixel. We tested the StarDist probability threshold separately on the five hand-annotated fields (0.01 to 0.69) and matched objects one-to-one by intersection over union (IoU; Table S2).

### 2.4 Pooling into metaspots

For each strategy, we kept single cells and built two kinds of pooled units at two coarse-graining levels, γ = 2 and γ = 5 (mean cells per unit). SuperSpot metaspots [17] group cells by walktrap community detection [26] on an 8-nearest-neighbour spatial graph whose edges are weighted by expression similarity. Spatial pooling runs the same algorithm on the same graph with equal edge weights; hence, the two differ only in the use of expression. Biologically, spatial pooling merges whatever cells lie next to each other; consequently, a unit at a tumour–stroma or follicle boundary can combine different cell types. Expression weighting instead tends to keep such neighbours apart, such that each metaspot is more likely to contain cells of one type or state. In both, the dendrogram is cut to reach the target number of units, and singletons are merged into their most strongly connected neighbour. Raw unique molecular identifier (UMI) counts were summed within each unit, rather than averaged after normalisation, so that a metaspot keeps the count statistics of a single, deeper profile and is normalised in the same way as a cell (Section 2.5). Summing raises the chance of detecting lowly expressed genes, such as TF targets, ligands and receptors, that are missed in individual cells, at the cost of averaging out cell-to-cell variation within the unit. Pooling level therefore sets the scale, from single cells to local micro-environments, at which biological signals are resolved.

### 2.5 Readouts

#### TF activity

Filtering was kept minimal. For Bin2cell and ENACT, genes detected in fewer than three 2 µm bins and bins without counts were removed before cells were assembled. Units without counts were dropped, and no minimum-gene or mitochondrial filter was applied. Metaspot counts were the raw counts summed over their member cells. We scored the CollecTRI regulons [11] with the univariate linear model (ULM) of decoupleR [12] on log-normalised counts (10,000 per unit), with at least five targets per TF and all detected genes as the background, which reproduces decoupler 2 exactly (maximum difference 5 × 10^−7^). We report the ULM score as the TF activity score; a positive score means that the TF’s targets are up.

#### Tissue domains

hdbench smooths the top 30 principal components over a 15-neighbour spatial graph and clusters them with Leiden [27] into a fixed number of domains (10, or the number of reference classes). As an external baseline, we ran BANKSY [13] (pybanksy 1.3.5; λ = 0.8, 15 neighbours, max_m = 1, 2,000 highly variable genes, 20 PCs, Leiden on a 50-neighbour graph).

#### Ligand–receptor signalling

For each pair in the LIANA consensus resource [15], we computed two scores. The local score of each unit is the geometric mean of the neighbourhood-smoothed ligand and receptor expression, scaled to the 99th percentile so that it runs from 0 to 1. The global score is the bivariate Moran’s I [16].

### 2.6 Evaluation

Each readout was mapped to the 8 µm scoring bins: each bin took the value of the nearest cell or metaspot centre within 15 µm, and bins with no unit within that distance were left out. Two tasks tested how well TF activity identifies tissue biology: predicting each bin’s RCTD cell type from TF activity (TF → cell type) and predicting its reference tissue region (TF → region). Both were scored as the balanced accuracy of a regularised logistic regression on the 200 most variable TFs. Cross-validation was five-fold and grouped by 200 µm spatial blocks, so that neighbouring bins never fall in both training and test sets. We also report the median area under the ROC curve (AUROC) of marker TFs for their cell type, the median Pearson r between cell-type TF profiles and the matched scRNA, and the Spearman ρ between TF activity and protein.

For pooled units and domains, we report metaspot cell-type purity, and the normalised mutual information (NMI) and adjusted Rand index of domains against the reference regions (Table S3).

To quantify uncertainty, we resampled 500 µm tissue blocks with replacement 1,000 times, using the same draws for both members of every comparison, and report 95% percentile intervals (Table S3).

To test the effect of sequencing depth directly, we thinned the UMI counts of CRC P2 and P5 to 25%, 50% and 75% by binomial sampling, kept the nuclei, cells and metaspot graph of the full run (CRC P2 median genes per cell fell from about 590 to 310 and 160 at 50% and 25%), and repeated pooling and scoring.

Significance was assessed against permutation nulls. For TF activity, each marker TF’s weights were assigned to random detected genes 1,000 times. For the tumour-edge analysis, we defined epithelium from EPCAM, KRT8, KRT20 and CDH17 (Otsu threshold on the smoothed score), computed each bin’s signed distance to the epithelial edge, and defined the rim contrast as the mean in the 0–40 µm stromal band minus the mean at 100–220 µm, divided by the standard deviation. The null shifted each feature map as a whole by at least 500 µm (toroidal shift, 1,000 times).

hdbench is written in Python 3.11 and uses Bin2cell 0.3.5, StarDist 0.9.2, decoupleR 2.2, Scanpy 1.11.5 [28], python-igraph and pybanksy 1.3.5. Whole-slide runs used the University of Pittsburgh Center for Research Computing cluster.

## 3 Results

### 3.1 Benchmarking Visium HD processing against orthogonal references

Five whole Visium HD slides were processed with hdbench (Fig. 1a–b). Each slide was split into overlapping 1.2 mm tiles, reconstructed with four strategies, pooled at three levels and scored with three readouts, giving 100 scored configurations. A typical slide yielded 270,000 to 570,000 ENACT +4 µm cells. Depending on the strategy, the median number of genes per cell ranged from 301 to 591 in CRC P2 and from 178 to 266 in tonsil, and expanded nuclear masks (77–82 µm^2^) were about twice the area of hand-drawn nuclei (37 µm^2^; Fig. 2c). Expansion stops where neighbouring nuclei meet, so masks grew about twofold rather than the more than fourfold expected for an isolated nucleus. Instead of RNA-derived labels alone, we scored each configuration against five kinds of independent reference (Fig. 1c): hand-drawn nuclei, a pathologist annotation, same-section IF, adjacent-section CODEX and matched scRNA.

**Fig. 1.**
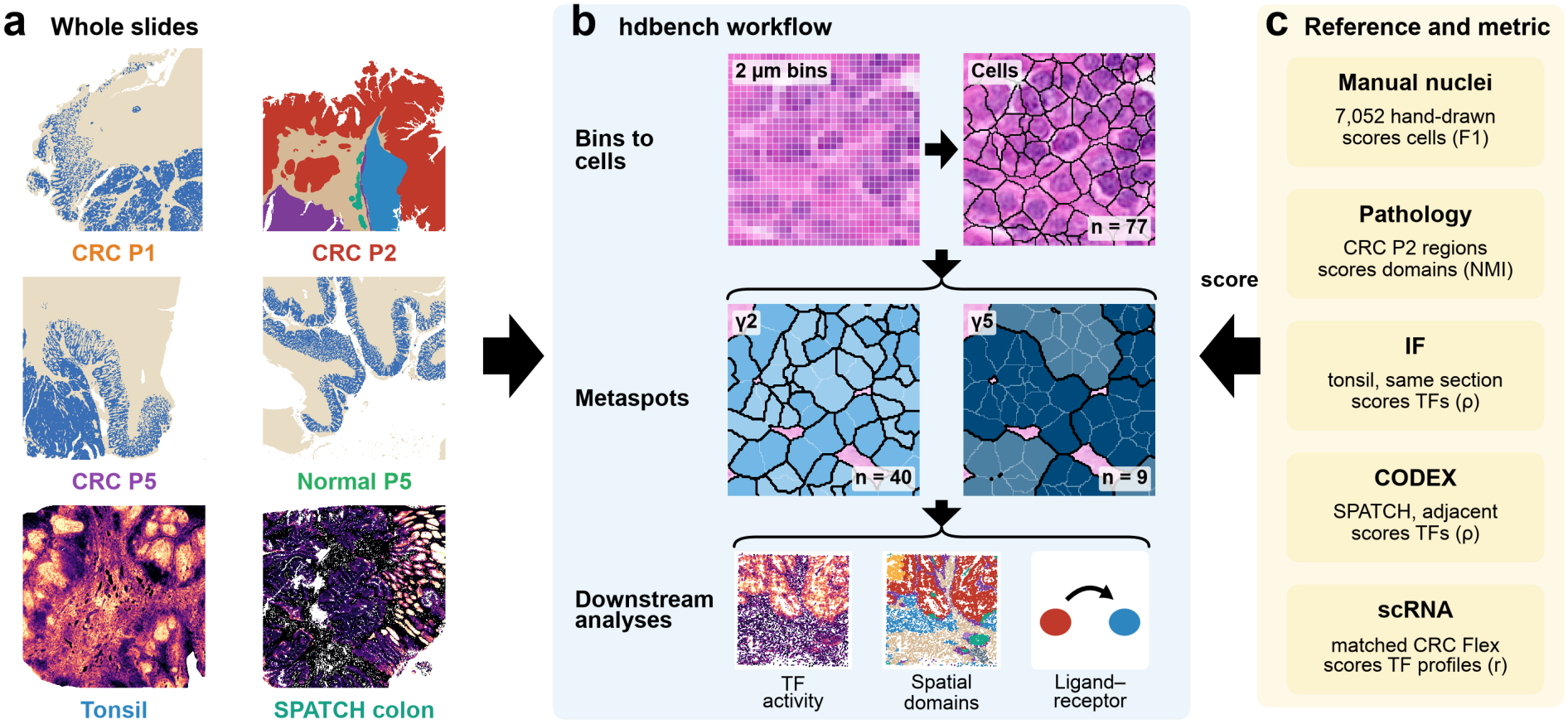
Benchmarking Visium HD processing against orthogonal references. (a) The six slides with their references: epithelium masks (CRC P1, P5, normal P5), pathologist regions (CRC P2), CD20 IF (tonsil) and pan-cytokeratin CODEX (SPATCH). (b) Workflow on a 60 µm CRC P2 field: 2 µm bins are rebuilt into cells (n = 77) and grouped into SuperSpot metaspots at γ = 2 (light blue, n = 40) and γ = 5 (dark blue, n = 9) for TF activity, domains and ligand–receptor (L–R) signalling. (c) Independent references and their metrics.

**Fig. 2.**
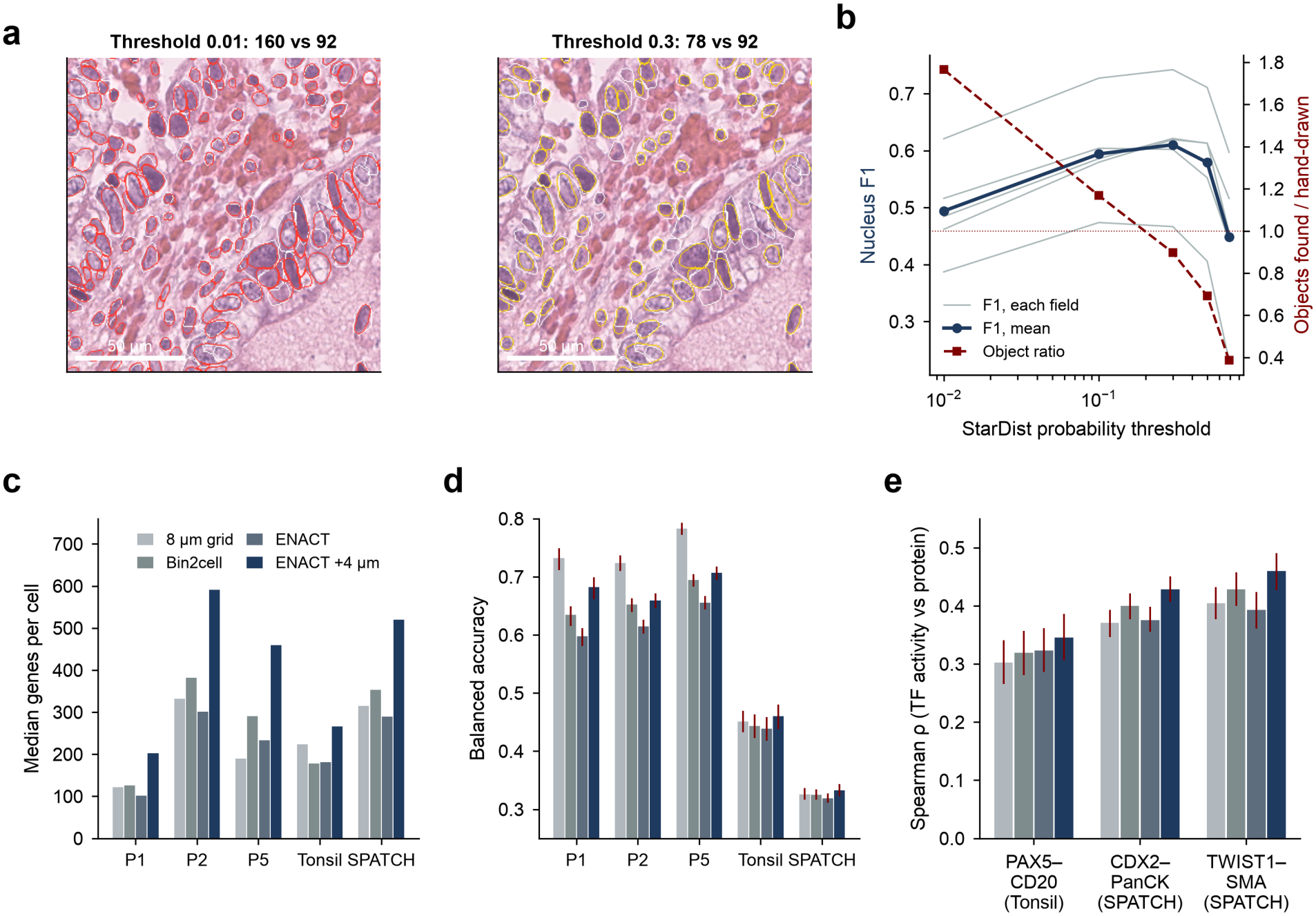
A lower StarDist threshold and nuclear expansion give the best cells. (a) SPATCH colon H&E field with hand-drawn nuclei (white) and StarDist nuclei at threshold 0.01, the Bin2cell default (red), and 0.3 (yellow). (b) Nucleus F1 against StarDist threshold for each of five fields (grey) and their mean (blue; left axis), with the ratio of detected to drawn nuclei (red dashed; right axis). (c) Median genes per cell. (d) Balanced accuracy of predicting RCTD cell types from TF activity. (e) Spearman ρ between TF activity and measured protein: PAX5–CD20 IF (tonsil); CDX2–pan-cytokeratin and TWIST1–SMA CODEX (SPATCH). Error bars (red), 95% block-bootstrap intervals.

### 3.2 A lower StarDist threshold and nuclear expansion give the best cells

All H&E-based strategies start from StarDist nuclei. Bin2cell calls StarDist with a probability threshold of 0.01, far below the model default of 0.69. Against 7,052 hand-drawn nuclei, the 0.01 threshold found 1.77 times too many objects and reached F1 0.49 at IoU ≥ 0.5 (Fig. 2a–b). A threshold of 0.1 to 0.3 found about as many objects as the annotators drew and reached F1 0.59 to 0.61. The model default missed most nuclei (0.39 times the drawn number, F1 0.45). The ranking held in each of the five hand-annotated 500 µm fields (Fig. 2b, grey lines). In every field, a threshold of 0.1 to 0.3 gave the highest F1, the Bin2cell setting over-segmented and the model default under-segmented. The advantage of the intermediate threshold is therefore not driven by a single field or tissue region.

Nuclear expansion then decided how much RNA each cell captured. ENACT +4 µm cells were about twice the area of hand-drawn nuclei (77 to 82 vs 37 µm^2^), as intended, and captured the most genes on every slide: 591 vs 301 to 383 in CRC P2, and 266 vs 178 to 225 in tonsil (Fig. 2c), and in each of the three colorectal tumours (Fig. S1). Among cell-based strategies, ENACT +4 µm also produced the best TF → cell-type prediction in the CRC slides (Fig. 2d) and the strongest agreement with protein on both protein-measured slides (Fig. 2e): PAX5 activity vs CD20 IF, ρ = 0.35 vs 0.30 to 0.32; CDX2 vs pan-cytokeratin CODEX, ρ = 0.43 vs 0.37 to 0.40; TWIST1 vs SMA, ρ = 0.46 vs 0.39 to 0.43. The 8 µm grid achieved the highest accuracy against RCTD cell-type labels in CRC. This advantage is probably in part circular: RCTD assigns cell types to the same 8 µm bins of the same transcripts [4]. Thus, the grid is scored on the very units from which its reference was derived, whereas cell-based strategies are scored only after mapping onto those bins (Section 2.6). By contrast, the protein comparisons do not share this bias, because protein was measured independently of the RNA and of any binning. We therefore treat them as the primary basis for ranking reconstruction strategies.

### 3.3 Pooling recovers tissue structure and protein signals

Pooling cells into metaspots sharpened every map we could check against measured protein (IF or CODEX; Fig. 3a–b). The fields shown were chosen automatically to contain about 40% high-protein area. In tonsil, PAX5 activity, the master regulator of B-cell identity, outlined B-cell follicles visible in CD20 IF, and its agreement with CD20 rose from ρ = 0.35 in single cells to 0.40 at γ = 2 and 0.43 at γ = 5 (+23%). In the independent SPATCH colon, CDX2 activity, which specifies intestinal epithelial identity, tracked pan-cytokeratin from ρ = 0.43 to 0.50 and 0.55 (+28%), and TWIST1, a mesenchymal regulator active in fibroblasts and smooth-muscle cells, tracked SMA from 0.46 to 0.52 and 0.56 (+22%; Fig. 3d). Pooling thus recovered the lineage programmes that separate the epithelial and stromal compartments of the colon. Maps for all four reconstruction strategies show the same pattern in tonsil (Figs. S2 and S3), the SPATCH colon (Figs. S4–S6) and a CRC P2 tumour-edge window (Figs. S7 and S8). In tonsil, pooling also sharpened the CXCL13→CXCR5 signal that organises B-cell follicles (Fig. S9). Prediction of the tissue region from TF activity improved on all five slides, by +3 to +4 percentage points (pp) of balanced accuracy at γ = 2 and +4 to +9 pp at γ = 5, with every 95% interval above zero (Fig. 3c; Table S4). This gain is expected biologically: tissue regions such as tumour epithelium, stroma or lymphoid follicles are defined by programmes shared across many neighbouring cells and therefore benefit most from the added signal of pooling.

**Fig. 3.**
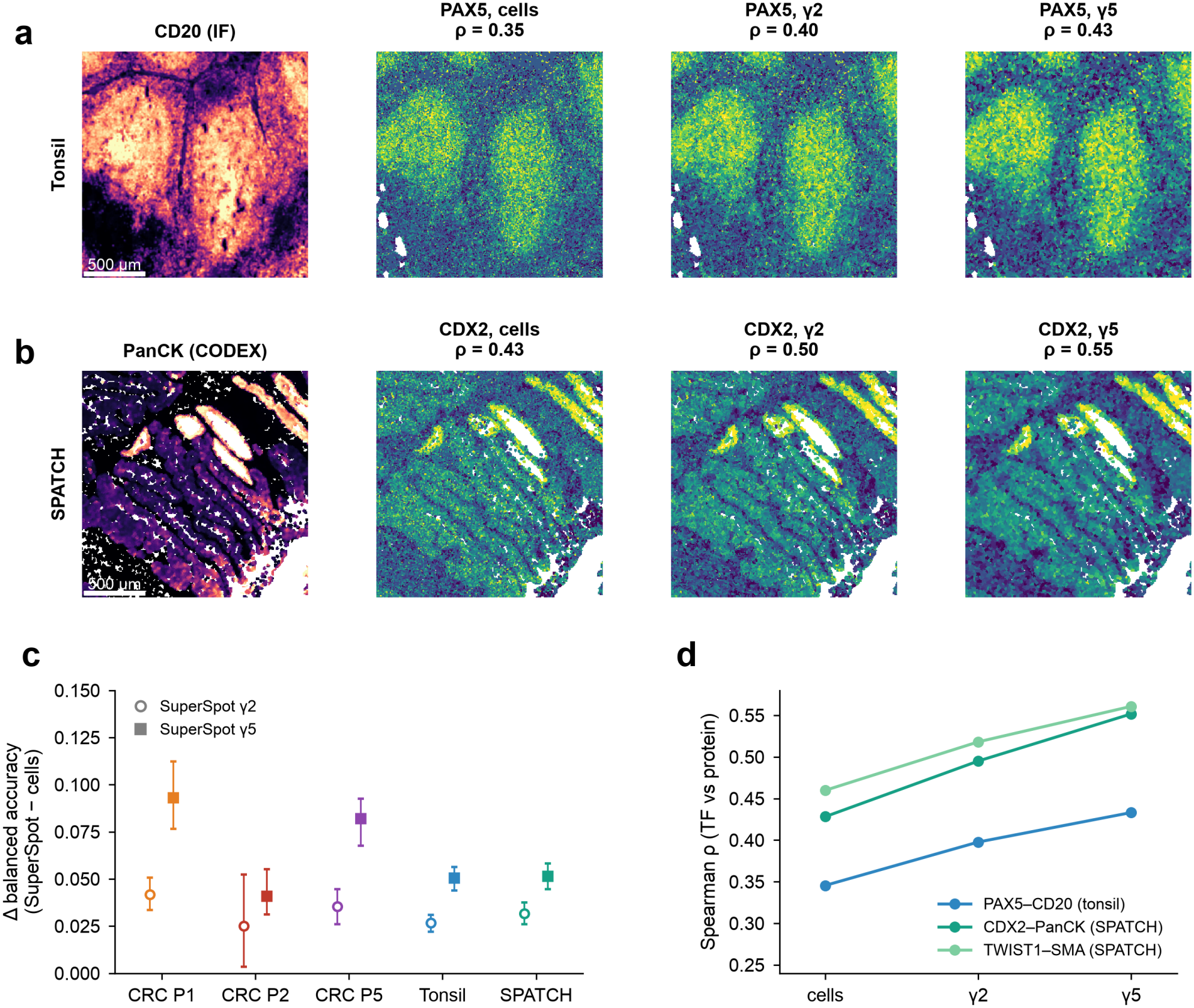
Pooling recovers tissue structure and protein signals. (a) Tonsil field: CD20 IF and PAX5 activity in ENACT +4 µm cells and SuperSpot γ = 2 and γ = 5. (b) The same for SPATCH colon: pan-cytokeratin (PanCK, CODEX) and CDX2 activity. (c) Change in tissue-region balanced accuracy, SuperSpot minus cells (0.01 = 1 pp). (d) TF–protein agreement across pooling levels.

These signals are not artefacts of the scoring. When each marker TF’s regulon was replaced by random genes 1,000 times, 57 of 63 marker TFs in the CRC slides beat the random null in single cells and 60 of 63 on γ = 2 metaspots, and all four TF–protein pairs beat it (p ≤ 0.008; Fig. S10, Table S5). T-cell TFs in tonsil sat at the null, which shows that their weak signal comes from sparse T-cell transcripts at this depth, not from the scoring method.

### 3.4 Sequencing depth sets how much to pool

How much pooling helps cell-type resolution depended on the data. On the shallow tonsil slide, γ = 5 metaspots predicted cell types better than single cells, whereas on the deeper CRC slides single cells already carried enough signal and resolved cell types best (Fig. 4e; Fig. S11). This pointed to sequencing depth as the factor that sets the optimal pooling level. Because tissue, patient and laboratory also differ between slides, we tested this directly by thinning the reads of CRC P2 and P5 to 25%, 50% and 75% while keeping the same nuclei and cells (Fig. 4a).

**Fig. 4.**
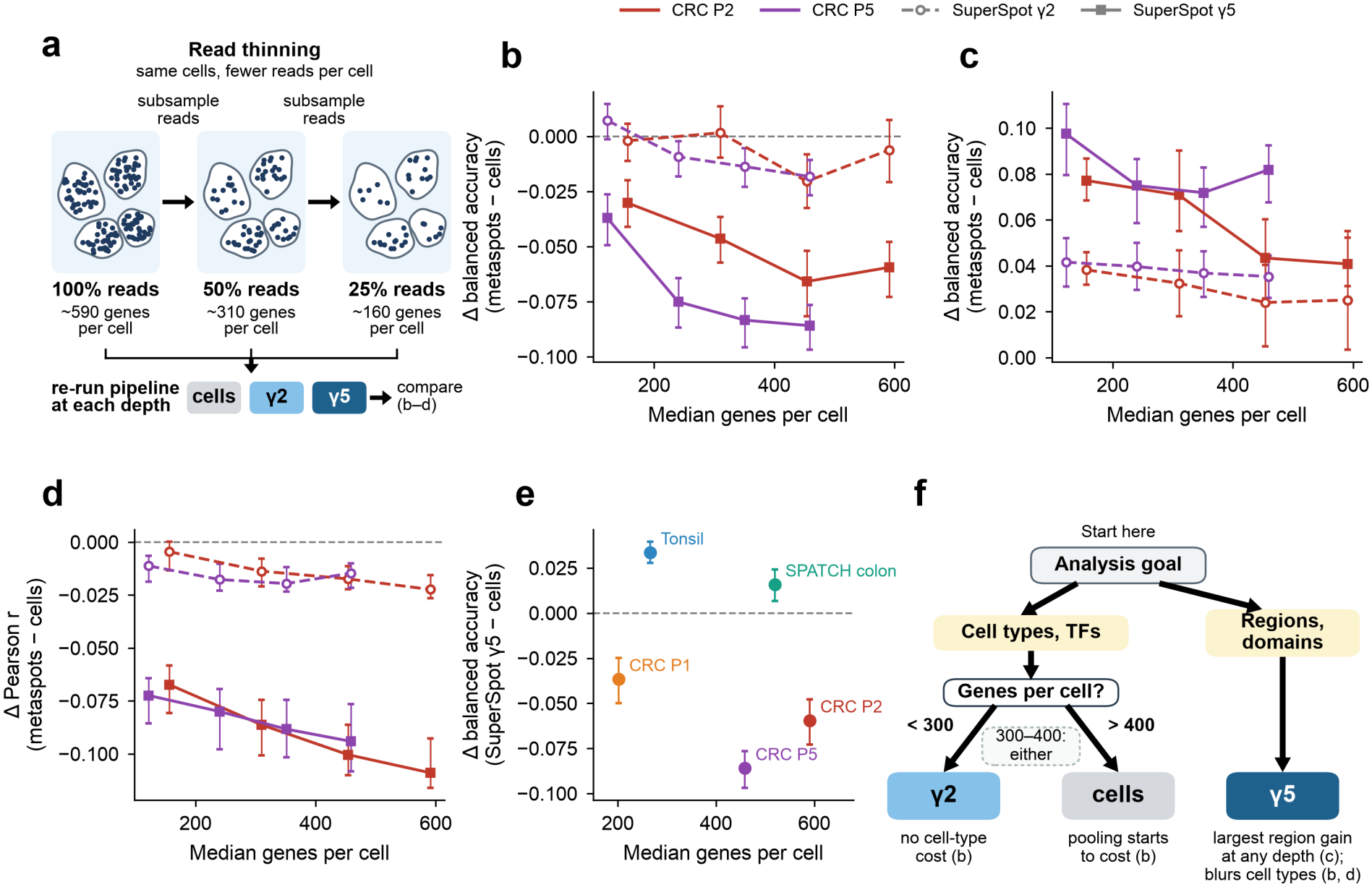
Sequencing depth sets how much to pool. (a) Read-thinning design: UMIs of CRC P2 and P5 thinned to 75%, 50% and 25% with cells fixed. (b–d) Pooling effect (metaspots minus cells) against median genes per cell: cell-type (b) and region (c) balanced accuracy (0.01 = 1 pp) and scRNA fidelity (d). (e) The same cell-type change on five whole slides. (f) Decision guide from b–e.

Depth alone reproduced the pattern within each slide (Fig. 4b; Fig. S12, Table S6): the more reads per cell, the more single cells outperformed γ = 5 metaspots. In P5 the change in cell-type accuracy went from −3.7 pp at 25% of reads (122 genes per cell) to −8.3 pp at 75% and −8.6 pp at full depth; in P2 it went from −3.0 to −6.6 pp, levelling off at full depth (−5.9 pp). Thinning to 25% of reads therefore roughly halved the cost of pooling (57% smaller in P5, 49% in P2). The 95% intervals at 25% and 75% did not overlap. Light pooling (γ = 2) came at no cost at the lowest depth (P2 −0.2 pp, P5 +0.7 pp, both intervals including zero) and cost at most 2 pp even at full depth. At the same time, the region-level gain of pooling shrank with depth (Fig. 4c), as did fidelity to the matched single-cell RNA (γ = 5: −0.07 at 25% to −0.10 at full depth; Fig. 4d). Depth is therefore the measurable quantity that sets the balance between resolution and signal, which makes the optimal pooling level predictable for a new dataset. From these curves we derive a simple rule (Fig. 4f): for cell-type and cell–cell questions, pool lightly (γ = 2) only below roughly 300 genes per cell and use single cells above roughly 400; for region-level questions, pool at γ = 5 at any depth.

### 3.5 Expression-aware metaspots beat spatial pooling and sharpen domains

At the same mean unit size, SuperSpot metaspots, which merge cells by expression as well as distance, outperformed plain spatial pooling in the colorectal slides. Across three patients, four reconstruction strategies and three metrics (cell-type purity, TF → cell type and fidelity to single-cell RNA), 35 of 36 differences at γ = 2 had 95% intervals above zero and none below (Fig. 5a; Figs. S13 and S14). Gains were up to +3 pp for purity and up to +6 pp for TF → cell type, largest in P5 and smallest in P1. In tonsil and SPATCH, differences were below 1 pp, thus the advantage depends on tissue as well.

**Fig. 5.**
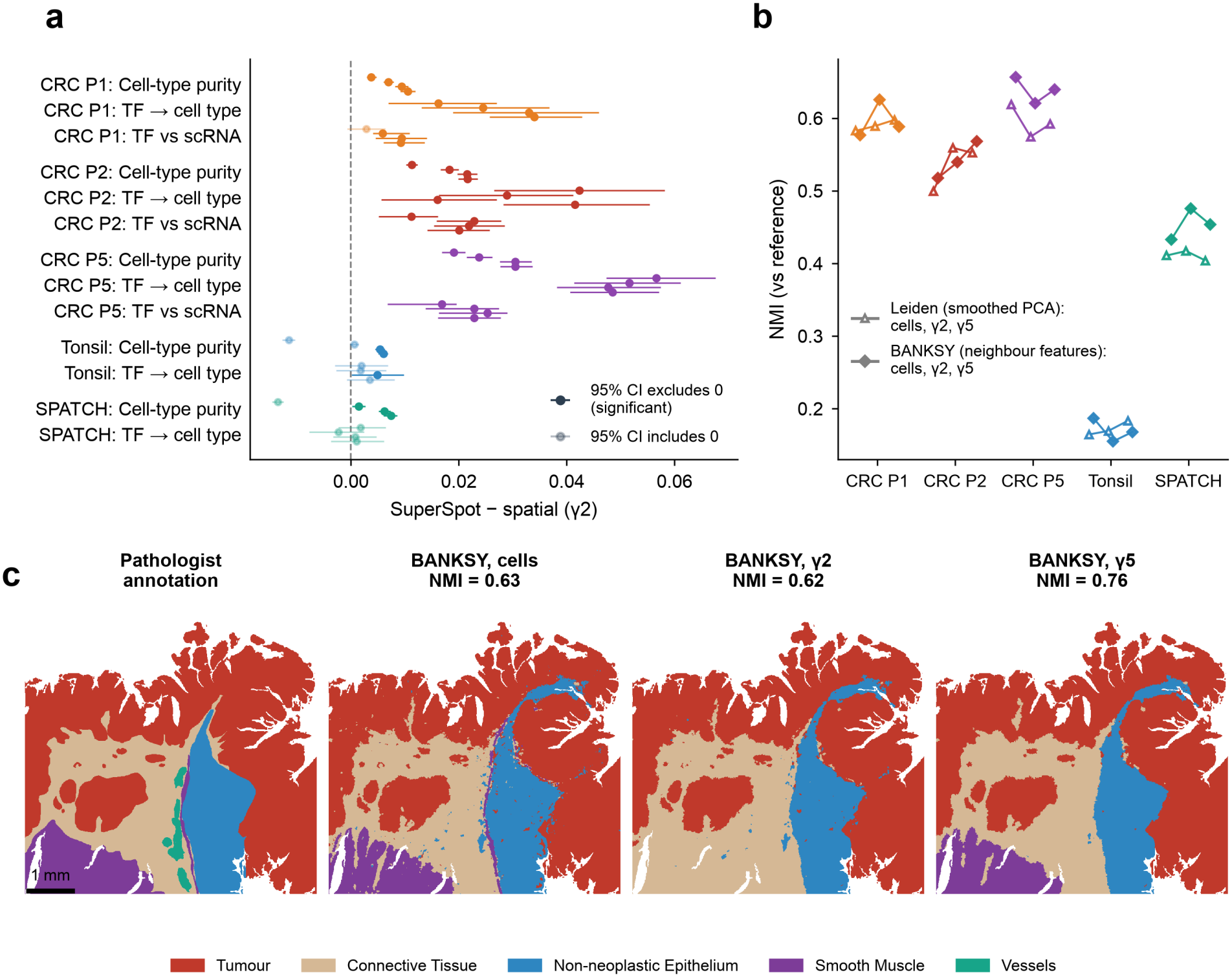
Expression-aware metaspots beat spatial pooling and sharpen domains. (a) Gain of SuperSpot over spatial pooling at γ = 2 in cell-type purity and TF → cell type (0.01 = 1 pp) and in TF vs scRNA (difference in Pearson r); one dot per slide and strategy; solid, 95% interval excludes zero. (b) NMI of ten domains with the reference regions on cells, γ = 2 and γ = 5. (c) CRC P2 pathologist annotation and five BANKSY domains on cells, γ = 2 and γ = 5.

Because expression-aware metaspots contain fewer mixed cell types than spatial units, we next asked whether they also yield more accurate tissue domains. With ten domains, BANKSY [13] matched or slightly exceeded hdbench’s default clustering on four of five slides (+0.02 to +0.04 NMI; Fig. 5b; Fig. S15, Table S7). The combination of BANKSY with SuperSpot γ = 5 recovered the pathologist’s five regions in CRC P2 best (NMI 0.76 vs 0.63 for BANKSY on single cells, +21%, and 0.64 for the default on γ = 5; Fig. 5c). Metaspots removed the cell-level speckle that split non-neoplastic mucosa into epithelium and stroma. Domain maps for six 1.2 mm windows (Fig. S16), the other two colorectal tumours (Fig. S17) and the SPATCH colon against CODEX niches (Fig. S18) show the same smoothing.

### 3.6 A tumour-specific SPP1 to CD44 rim at the colorectal tumour edge

Having established a depth-aware default workflow, we applied it to a question that needs both cellular resolution and whole-slide context. We asked which transcriptional programmes distinguish colorectal tumours from normal colon, and where in the tissue they arise. Patient P5 provided tumour and normal colon from the same individual, which controls for patient-level variation. Using one shared colour scale, the activity of the proliferative regulators MYC and E2F1 marked the tumour epithelium (mean 5.1 vs 3.3 for MYC and 0.76 vs −0.10 for E2F1 in epithelium), whereas it remained low in normal crypts (Fig. 6a; Fig. S19), consistent with Wnt/β-catenin-driven activation of MYC and its proliferative targets in colorectal cancer [29, 30].

**Fig. 6.**
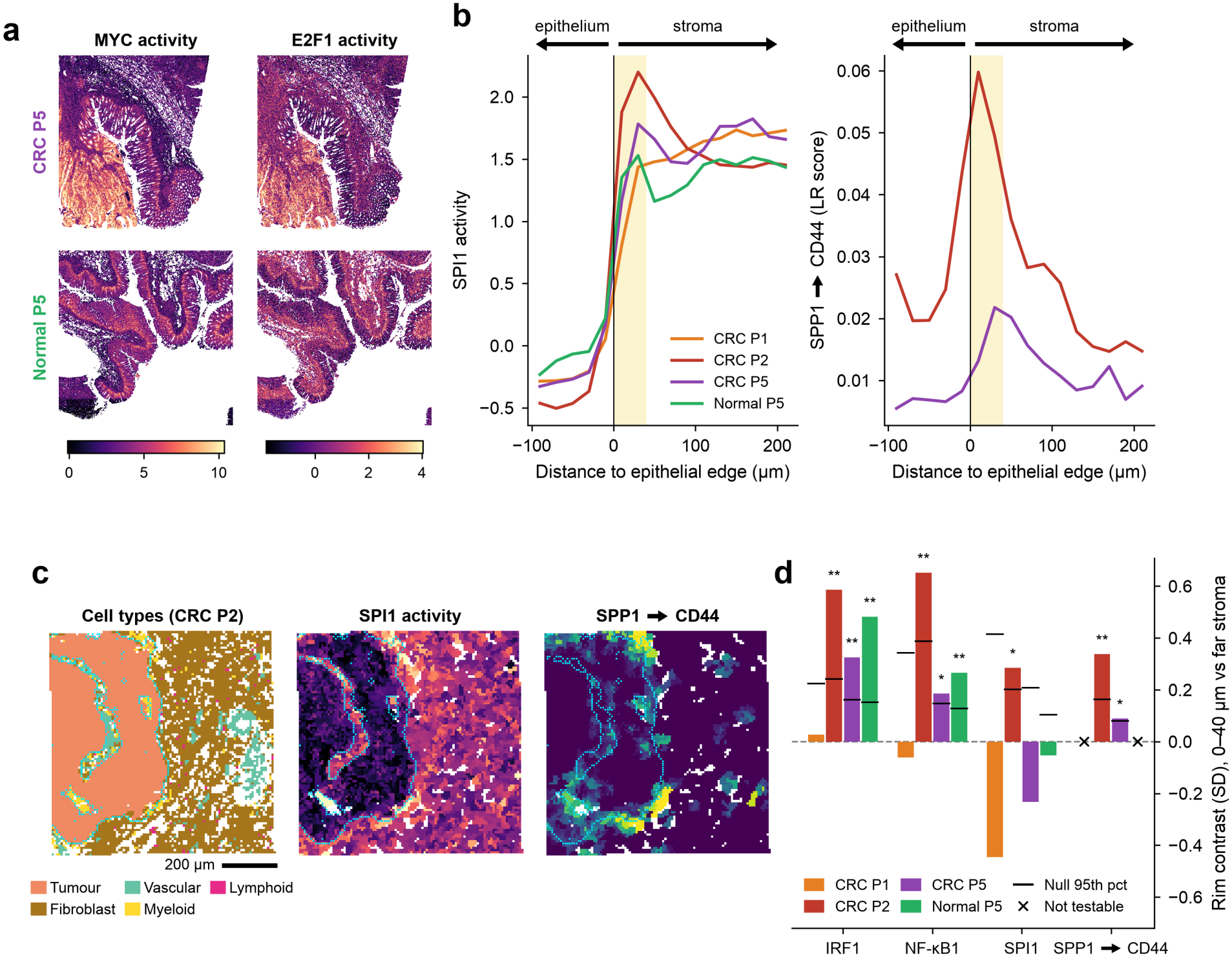
A tumour-specific SPP1 to CD44 rim at the colorectal tumour edge. (a) MYC and E2F1 activity (SuperSpot γ = 2) in tumour and normal colon of patient P5. (b) SPI1 activity and SPP1→CD44 score (CRC P2 and P5 only) against signed distance to the epithelial edge; shaded, 0–40 µm rim. (c) CRC P2 field: RCTD cell types of 8 µm bins, SPI1 activity and SPP1→CD44 score; cyan, epithelial edge. (d) Rim contrast per feature and slide; black bars, 95th percentile of 1,000 toroidal shifts; * p < 0.05, ** p < 0.01; ×, not testable.

At the epithelial edge, IRF1 and NF-κB1 (NFKB1) activity rose in the first 40 µm of stroma in both tumour and normal colon (permutation p = 0.001 in each), indicating that this part of the edge signal is not tumour-specific (Fig. 6b, d; Fig. S20, Table S8). In contrast, the macrophage TF SPI1 (PU.1) [31] and the SPP1→CD44 interaction, linked to SPP1+ macrophages at colorectal tumour boundaries [25, 32], formed a tumour-specific rim. In CRC P2, SPI1 (p = 0.016) and SPP1→CD44 (p = 0.001) peaked within 40 µm of the tumour epithelium (Fig. 6b–d; Figs. S21–S24). In CRC P5, SPP1→CD44 was weaker but still significant (p = 0.038). In CRC P1 and normal colon, neither was detected. In a 0.8 mm CRC P2 field with a simple epithelial boundary, myeloid bins lined the stroma along the edge, where SPI1 and SPP1→CD44 peaked (Fig. 6c). The rim therefore varies between patients, which hdbench measures directly on whole slides. SuperSpot γ = 2 kept this thin rim sharp while removing single-cell dropout noise, whereas γ = 5 began to blur it (Fig. S25).

## 4. Discussion

Visium HD profiles the whole transcriptome at subcellular resolution across entire tissue sections. This offers more analytical flexibility than any earlier sequencing-based spatial platform. However, it also requires a series of preprocessing decisions whose consequences have rarely been tested. By scoring these decisions against protein, pathology and manual segmentation rather than RNA-derived labels, our results turn three of them, namely how to reconstruct cells, how much to pool them and whether pooling should use expression, into evidence-based defaults.

First, our results clarify how cells should be reconstructed from Visium HD bins. A StarDist threshold of 0.1 to 0.3 detected nuclei better than the much lower Bin2cell default, and a 4 µm expansion of StarDist nuclei, followed by ENACT’s area-weighted assignment of bins (ENACT +4 µm), yielded the most informative cells. This agrees with ENACT [3] and with recent studies that report higher RNA recovery after expansion [8, 9], and adds a direct test against hand-drawn nuclei and protein. Expanded cells are, however, only approximations of true cell outlines. A fixed 4 µm expansion recovers cytoplasmic transcripts; however, in densely packed tissue it can also capture transcripts from adjacent cells, such that expanded profiles are partly mixed [6–9]. In our data, the gain in captured transcripts outweighed this contamination for TF activity and protein agreement. Readouts that depend on precise cell identity at boundaries, such as rare cell types or direct cell–cell contacts, may instead benefit from boundary-aware or expression-guided segmentation [6, 7].

Second, and most importantly, our results show how much reconstructed cells should be pooled for each type of biological question. Pooling always helped region-level readouts and protein agreement, whereas its cost in cell-type resolution depended on depth. The read-thinning experiment separates depth from tissue and patient, which cross-slide comparisons cannot do. This matters beyond our datasets: sequencing depth per cell varies with tissue, fixation, probe design and how deeply a library is sequenced. A rule based on genes per cell transfers across these factors more readily than a fixed recommendation. Metacell methods for dissociated cells face the same trade-off [18–20]. Our data show that it is sharper on Visium HD because each reconstructed cell is shallower.

Third, beyond how much to pool, the way cells are grouped also matters: units that respect expression differences can preserve biological signal better than units defined by proximity alone. Expression-aware metaspots [17] beat spatial pooling consistently in colorectal cancer, though not in tonsil or the SPATCH colon. A likely reason is that colorectal tumours interleave epithelium and stroma at a scale where neighbouring cells often differ. Using expression therefore keeps metaspots pure. Tonsil follicles and the SPATCH section, in contrast, are more homogeneous at the metaspot scale. Metaspots also improved an external domain method, BANKSY [13], which suggests that pooling and domain detection should be chosen together rather than benchmarked separately [14, 21].

Finally, the biological case study demonstrates that the optimised workflow can resolve tumour-specific signalling niches on whole slides, and can expose signals that a tumour-only analysis would have misattributed to cancer. SPP1+ macrophages and their interaction with CD44 at the tumour boundary are known in colorectal cancer [25]. Whole-slide edge profiles with a spatial permutation null showed that this rim is tumour-specific but varies between patients, while IRF1 and NF-κB1 activity also rises at the normal epithelial edge. Without the matched normal colon, the latter would have looked like a tumour feature.

Beyond these findings, our study has several limitations, the first of which lies in the reference data themselves. RCTD labels come from the same RNA and favour the 8 µm grid, so we relied on protein and pathology for the key comparisons. CODEX was measured on an adjacent section, which caps cell-level agreement. We tested one TF method (ULM with CollecTRI), which ranks well in perturbation benchmarks [33, 34], and one external domain method. Spatially aware TF models could be compared within the same framework. T-cell TFs could not be recovered at the depths we studied. The depth experiment used two colorectal slides; extending it to other tissues and fresh-frozen samples would test how general the thresholds are. Spatial analysis frameworks such as Squidpy [35] and dedicated cell–cell communication tools [15, 16, 22] could be plugged into hdbench and compared in the same way.

## 5. Conclusions

Reliable biology from Visium HD depends on preprocessing choices that are usually made by default rather than by evidence. By testing these choices against protein, pathology and manual segmentation, this study establishes a validated workflow in place of such defaults. Nuclei are detected with StarDist at a probability threshold of 0.1–0.3, expanded by 4 µm and pooled into expression-aware metaspots whose size is matched to the number of genes captured per cell. Applied to whole slides, this workflow sharpened TF and domain maps and resolved a tumour-specific SPP1→CD44 niche at the colorectal tumour edge. hdbench scores every configuration against the same independent references and scales to whole slides. Any new method can therefore be added and ranked on equal terms, and the evaluation can be repeated as new segmentation, pooling and inference methods appear and as Visium HD is applied to new tissues. Benchmarks anchored in orthogonal references should therefore become a routine step in establishing analysis practice for high-definition spatial transcriptomics.

## Data and code availability

All Visium HD data are public: the 10x colorectal atlas and matched Chromium Flex data [1] (GEO GSE280318 and 10x Genomics datasets), the pathologist annotation [24], the 10x tonsil dataset with immunofluorescence, and the SPATCH colon dataset with CODEX and manual segmentation [23]. hdbench and all code needed to reproduce the results are available at https://github.com/sislam99/hdbench. Supplementary Tables S2–S8 are provided as Supplementary Data.

## Declaration of generative AI use

During the preparation of this work the author used Claude (Anthropic) to assist with code development, schematic diagram preparation, grammar checking, and manuscript editing. The authors reviewed and revised the content and take full responsibility for the published work.

## Acknowledgements

This research was supported in part by the University of Pittsburgh Center for Research Computing through the resources provided.

