## Supplementary information for "Evidence-based reconstruction of cells and tissue domains from Visium HD resolves a tumour-specific signalling niche"


Saiful Islam


### Supplementary figures

All maps are drawn on the same 8 μm scoring bins. Strategy names follow Section 2.3: 8 μm grid, Bin2cell [2], ENACT (area-weighted) [3] and ENACT +4 μm (4 μm nuclear expansion). “TF activity” on colour bars and axes is the ULM score [12] of CollecTRI regulons [11], the t-value of decoupleR’s univariate linear model; a positive score means the TF’s targets are up. “LR score” is the local ligand–receptor score of each unit, the geometric mean of its neighbourhood-smoothed ligand and receptor expression scaled to the 99th percentile, so it runs from 0 to 1. $\gamma$ is the mean number of cells per metaspot. Changes in balanced accuracy and metaspot purity are given in percentage points (pp); where axes show fractions, 0.01 = 1 pp. Changes in Spearman $\rho$ and NMI are given as raw values, with the relative change in parentheses. $\Delta r$ (change in single-cell RNA fidelity), $\Delta$AUROC and $\Delta$NMI are raw differences. Reference numbers refer to the main-text reference list.

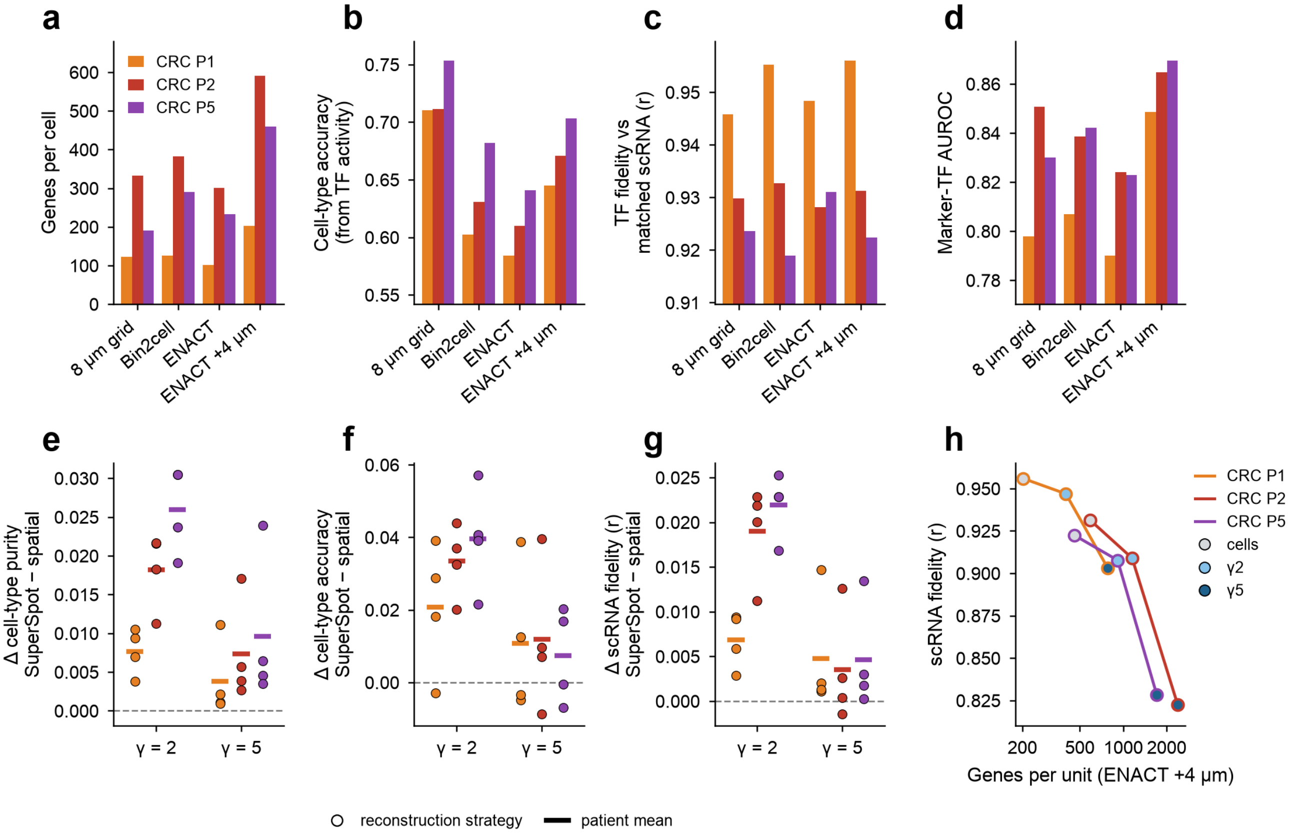


**Fig. S1. Replication across three colorectal tumours.** Whole slides of CRC P1 (orange), P2 (red) and P5 (purple). (a–d) Single cells or 8 µm bins for each reconstruction strategy: (a) median genes per cell; (b) balanced accuracy of predicting the RCTD cell type from TF activity; (c) Pearson r between cell-type TF profiles and the matched Chromium Flex single-cell RNA; (d) median AUROC of marker TFs for their cell type. (e–g) SuperSpot minus spatial pooling at $\gamma = 2$ and $\gamma = 5$ for (e) metaspot cell-type purity and (f) cell-type accuracy from TF activity (pp; axes in fractions, 0.01 = 1 pp) and (g) single-cell RNA fidelity ($\Delta r$); circles, the four reconstruction strategies; dashes, patient mean (key below e–g). (h) Single-cell RNA fidelity against genes per unit for ENACT +4 µm cells and SuperSpot $\gamma = 2$ and $\gamma = 5$ metaspots; line colour, slide; symbol fill, unit level (grey, cells; light blue, $\gamma = 2$; dark blue, $\gamma = 5$). ENACT +4 µm captures the most genes in every patient, and SuperSpot beats spatial pooling at $\gamma = 2$ in all patients, with the gain shrinking at $\gamma = 5$. Related to Figs. 2 and 5.

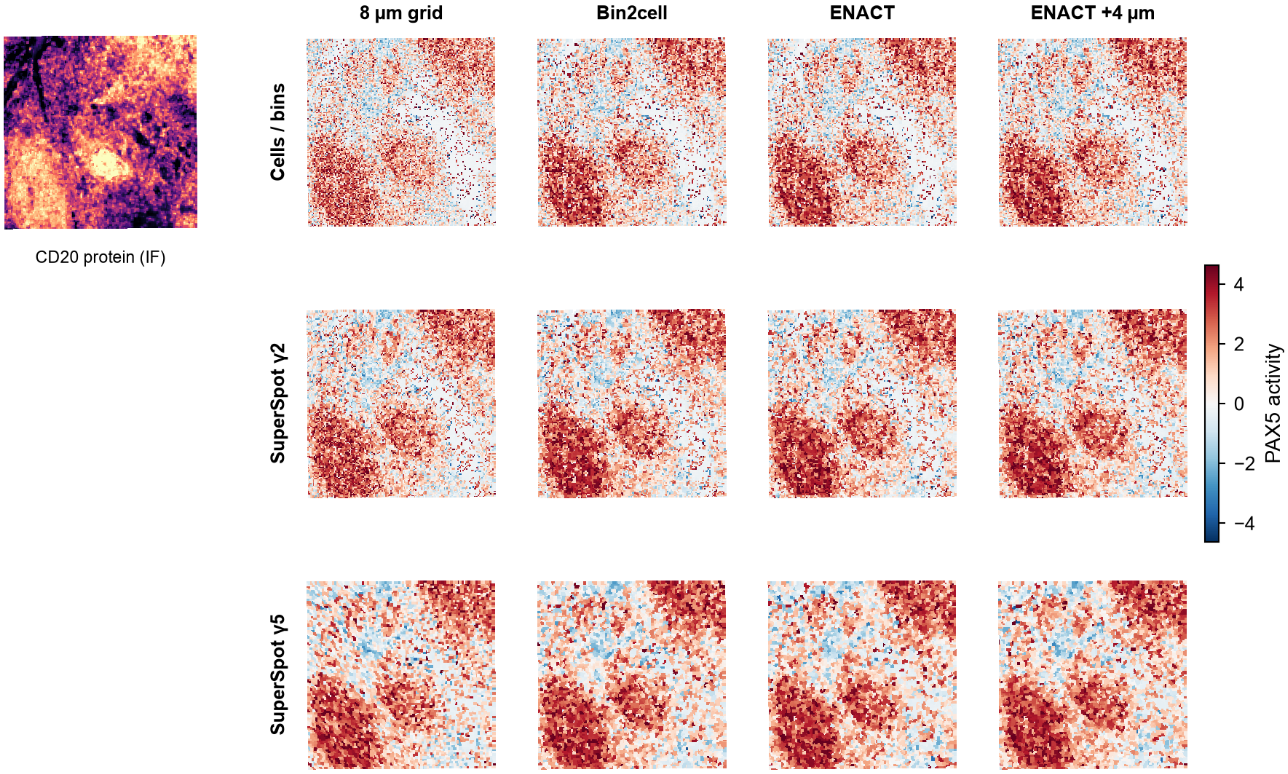



**Fig. S2. Tonsil follicle-rich window: PAX5 activity.** Tonsil (10x Visium HD, fresh frozen). Left, CD20 immunofluorescence on the same section. Columns: 8 µm grid, Bin2cell, ENACT and ENACT +4 µm. Rows: single cells (or 8 µm bins), SuperSpot $\gamma = 2$ and $\gamma = 5$ metaspots. One colour scale is shared by all panels. PAX5, the master regulator of B-cell identity, outlines the CD20+ follicles, and pooling ($\gamma = 5$) sharpens this pattern in this shallow tissue. For ENACT +4 µm, whole-slide agreement with CD20 rises from $\rho = 0.35$ in single cells to 0.40 at $\gamma = 2$ and 0.43 at $\gamma = 5$ (+23%). Related to Fig. 3a.

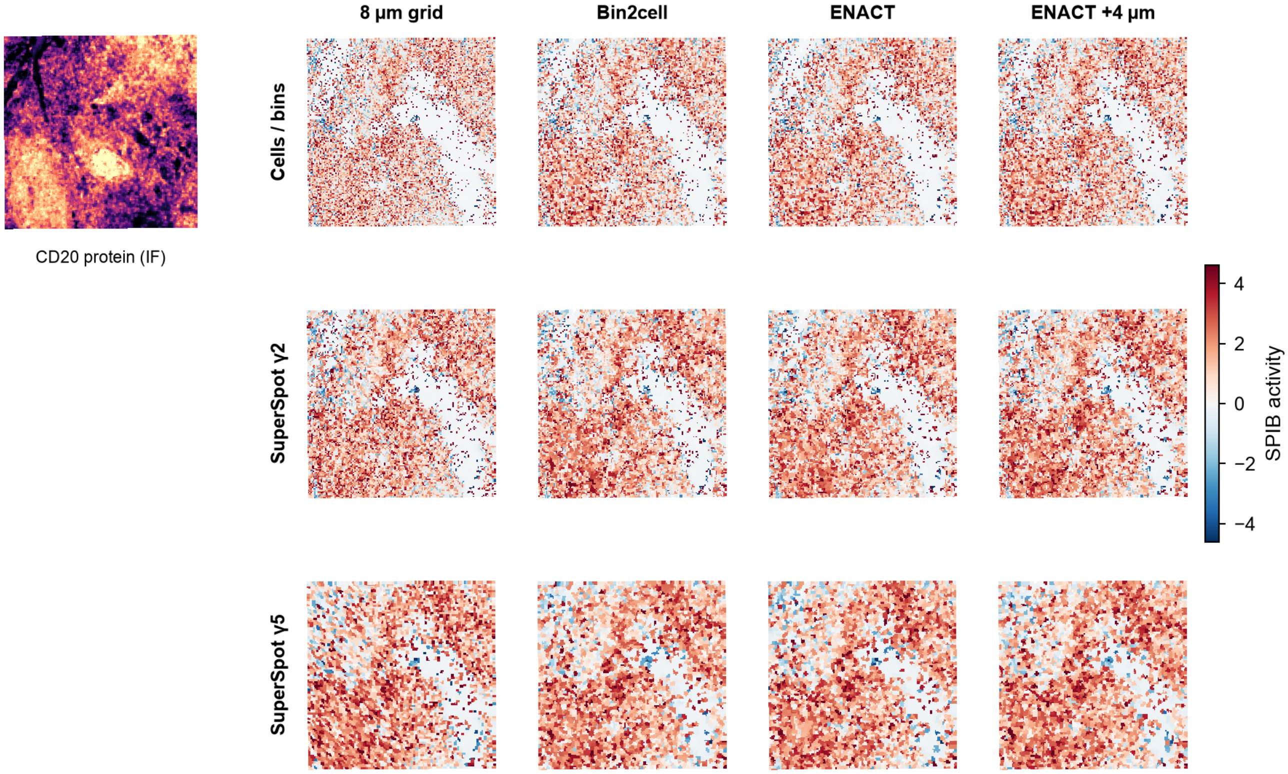


**Fig. S3. Tonsil follicle-rich window: SPIB activity.** Layout as in Fig. S2. SPIB, a B-cell and plasmacytoid TF, follows the CD20+ follicles, and pooling sharpens the follicle pattern. Related to Fig. 3a.

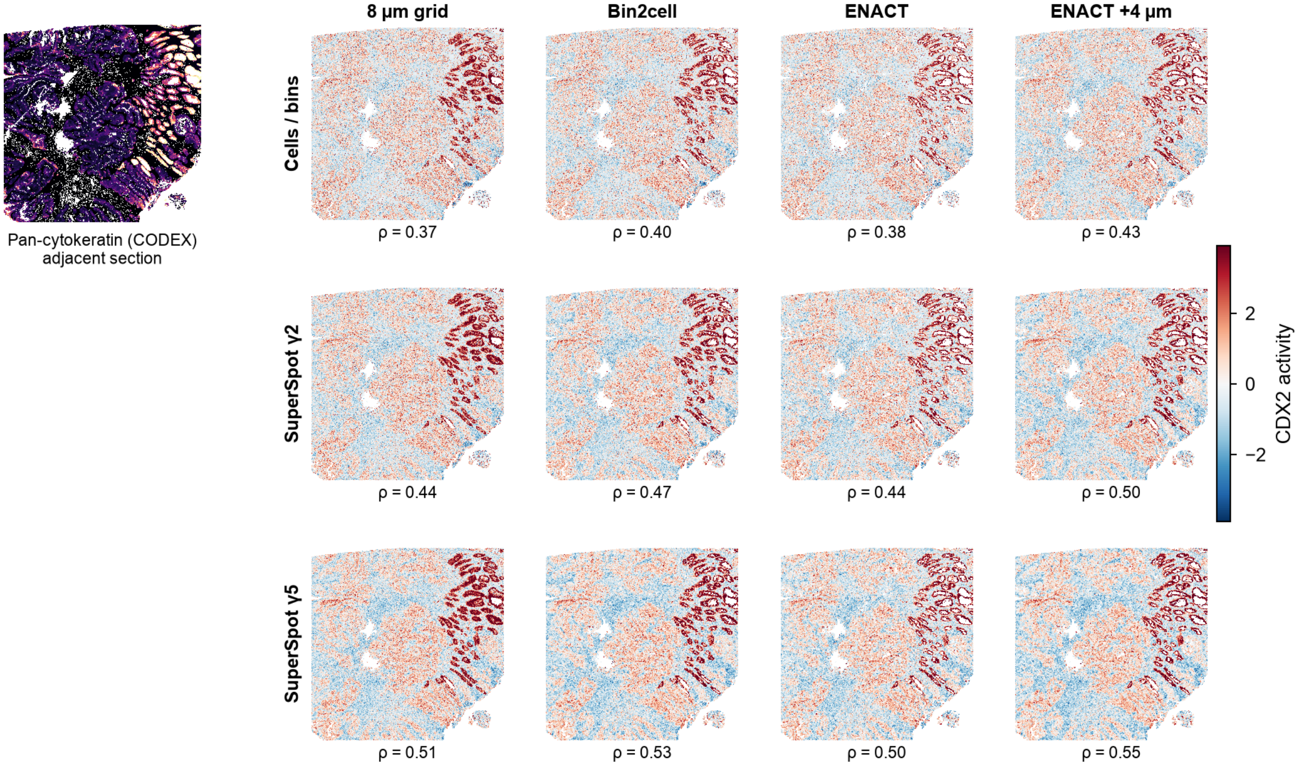


**Fig. S4. SPATCH colon whole slide: CDX2 activity against pan-cytokeratin.** SPATCH colorectal adenocarcinoma (Visium HD, FFPE, independent laboratory [23]). Left, pan-cytokeratin CODEX on the adjacent section, registered by the SPATCH authors (mean within each 8 µm bin). Columns: the four reconstruction strategies. Rows: single cells, SuperSpot $\gamma = 2$ and $\gamma = 5$. Spearman $\rho$ with the protein is given under each map; one colour scale is shared by all panels. For ENACT +4 µm, $\rho$ rises from 0.43 in single cells to 0.50 at $\gamma = 2$ and 0.55 at $\gamma = 5$ (+28%). Related to Fig. 3b, d.

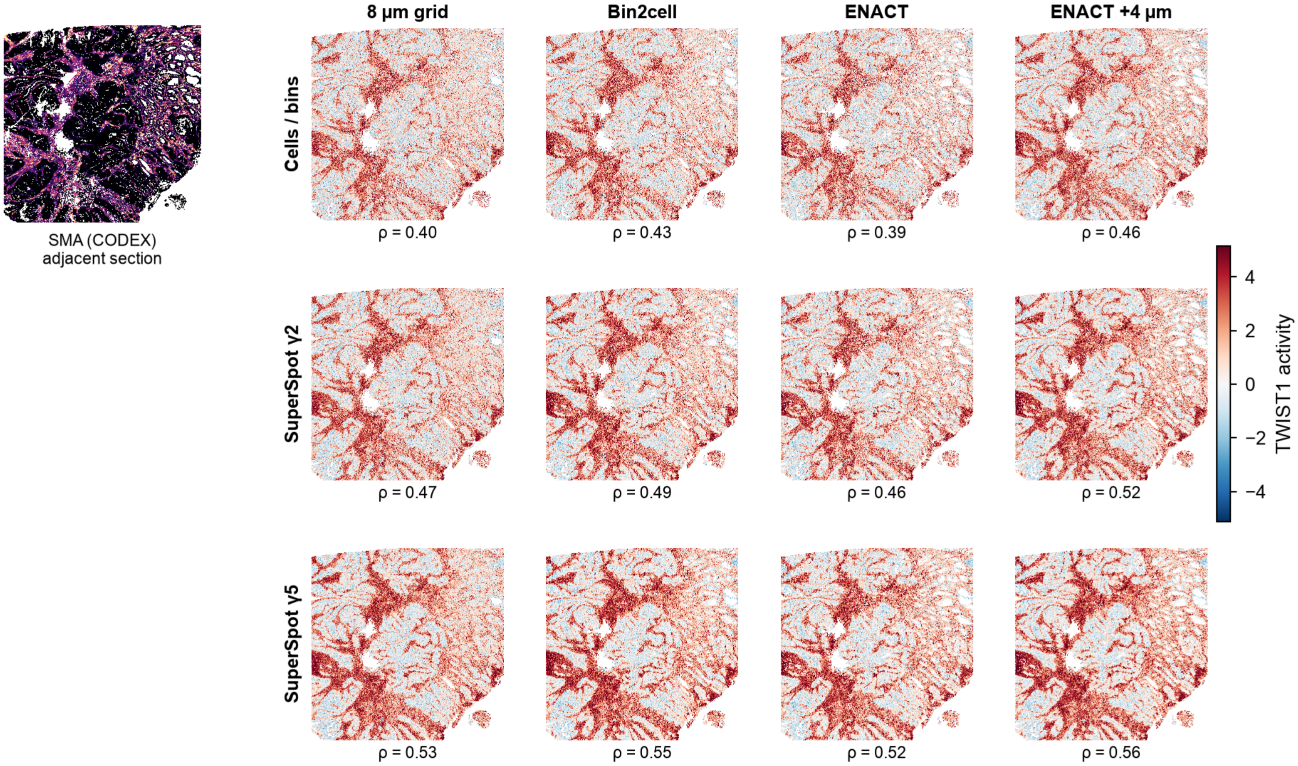


**Fig. S5. SPATCH colon whole slide: TWIST1 activity against SMA.** Layout as in Fig. S4, with α-smooth muscle actin (SMA) CODEX as the protein. For ENACT +4 µm, $\rho$ rises from 0.46 in single cells to 0.52 at $\gamma = 2$ and 0.56 at $\gamma = 5$ (+22%). Related to Fig. 3d.

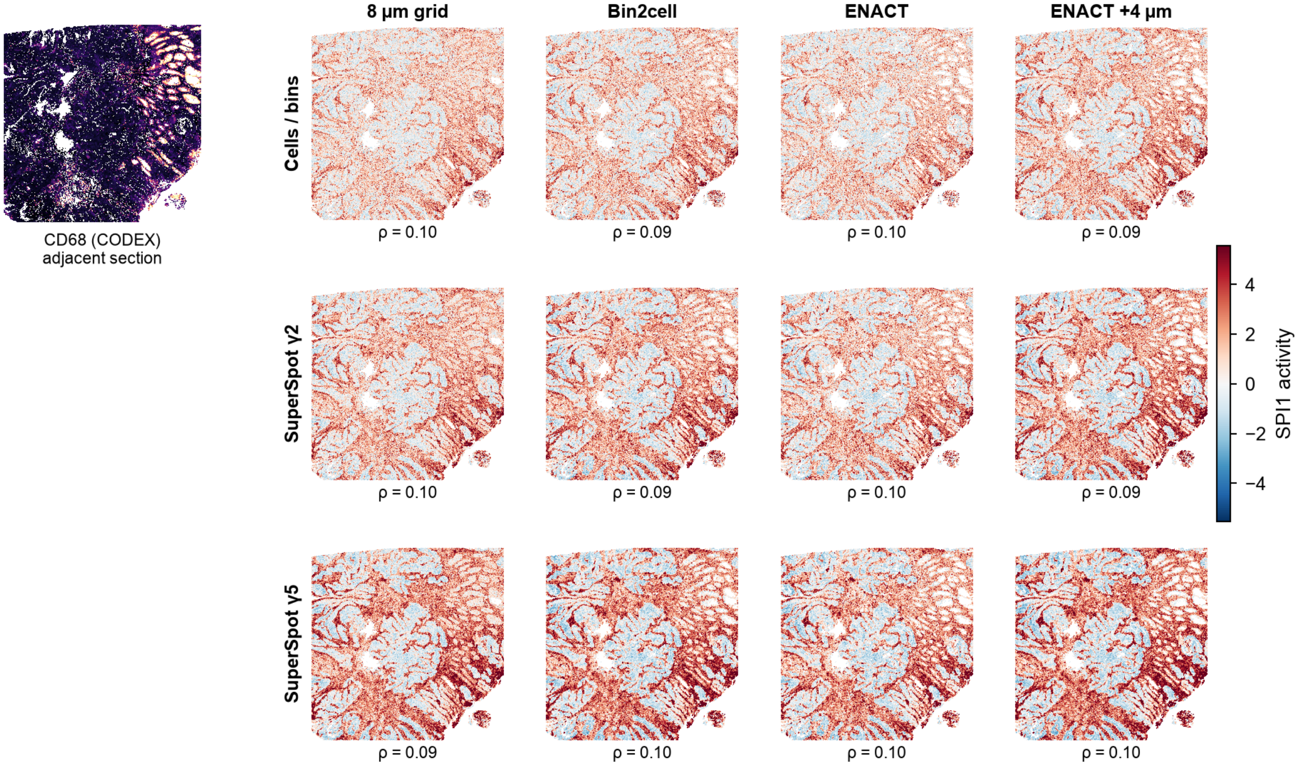


**Fig. S6. SPATCH colon whole slide: SPI1 activity against CD68.** Layout as in Fig. S4, with the macrophage marker CD68 (CODEX) as the protein. Related to Fig. 3d.

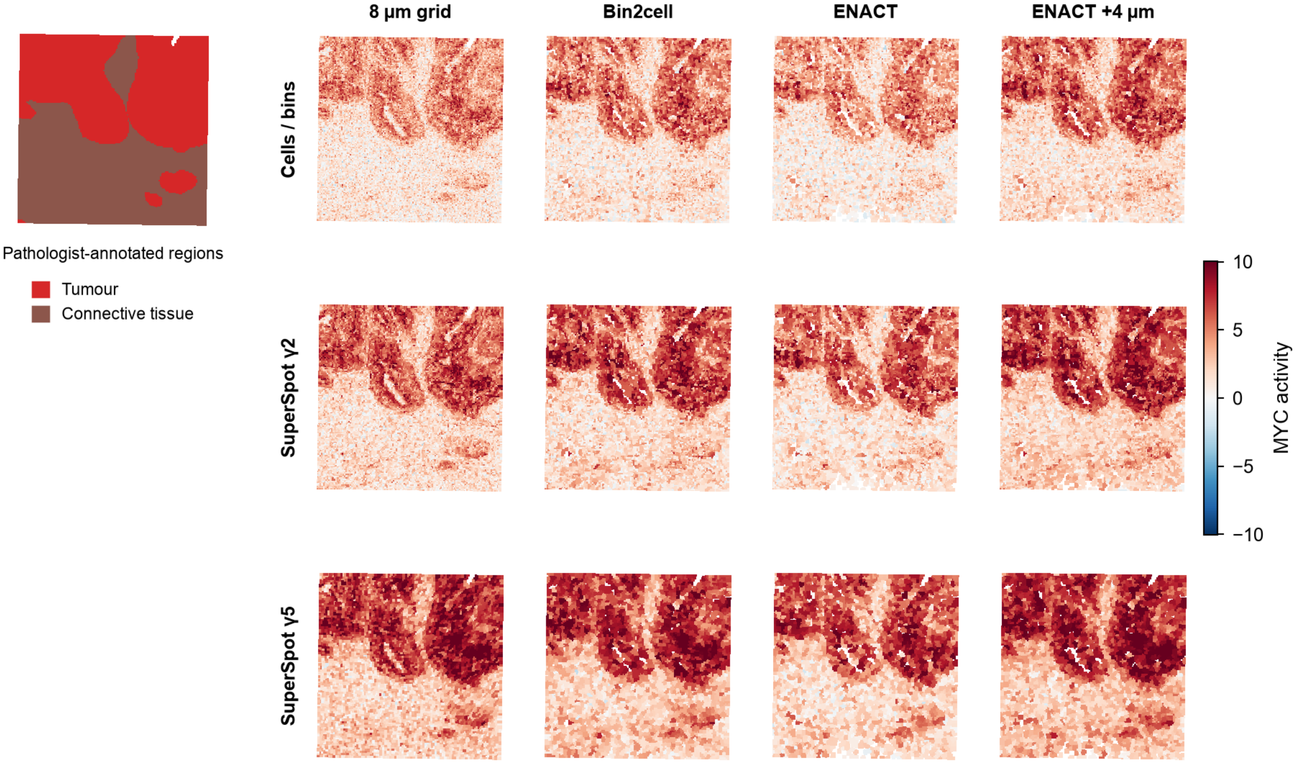


**Fig. S7. CRC P2 tumour-edge window: MYC activity.** Colorectal cancer P2 (10x Visium HD, FFPE). Left, the pathologist annotation [24]. Columns and rows as in Fig. S2; one colour scale per figure. MYC activity follows the pathologist’s tumour region. Related to Figs. 3 and 6.

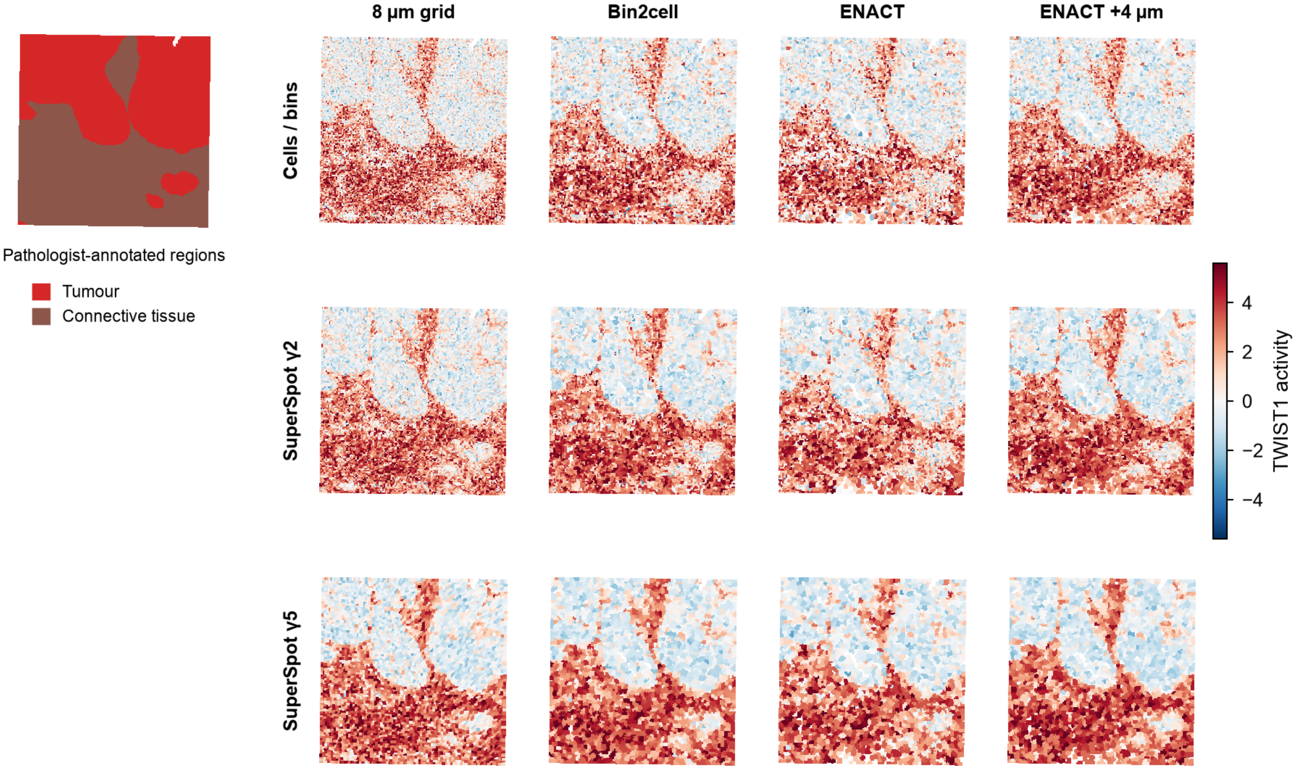


**Fig. S8. CRC P2 tumour-edge window: TWIST1 activity.** Layout as in Fig. S7. TWIST1 activity follows the connective tissue and stays low in the tumour. Related to Fig. 3.

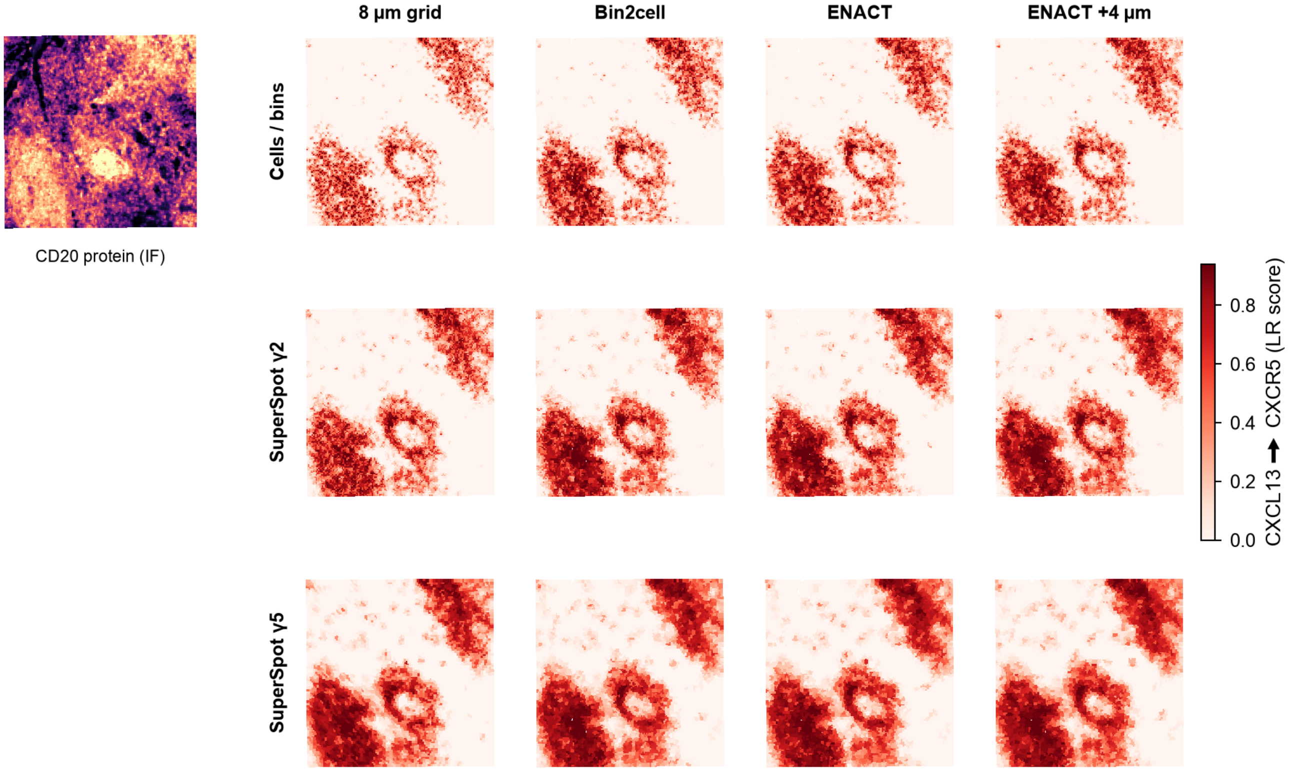



**Fig. S9. Tonsil follicle-rich window: CXCL13→CXCR5.** Layout as in Fig. S2, showing the local CXCL13→CXCR5 ligand–receptor score, the chemokine axis that organises B-cell follicles. The score outlines the CD20+ follicles (AUROC 0.79 for IF follicles in ENACT +4 µm cells), and pooling sharpens it in this shallow tissue. Related to Section 3.3.

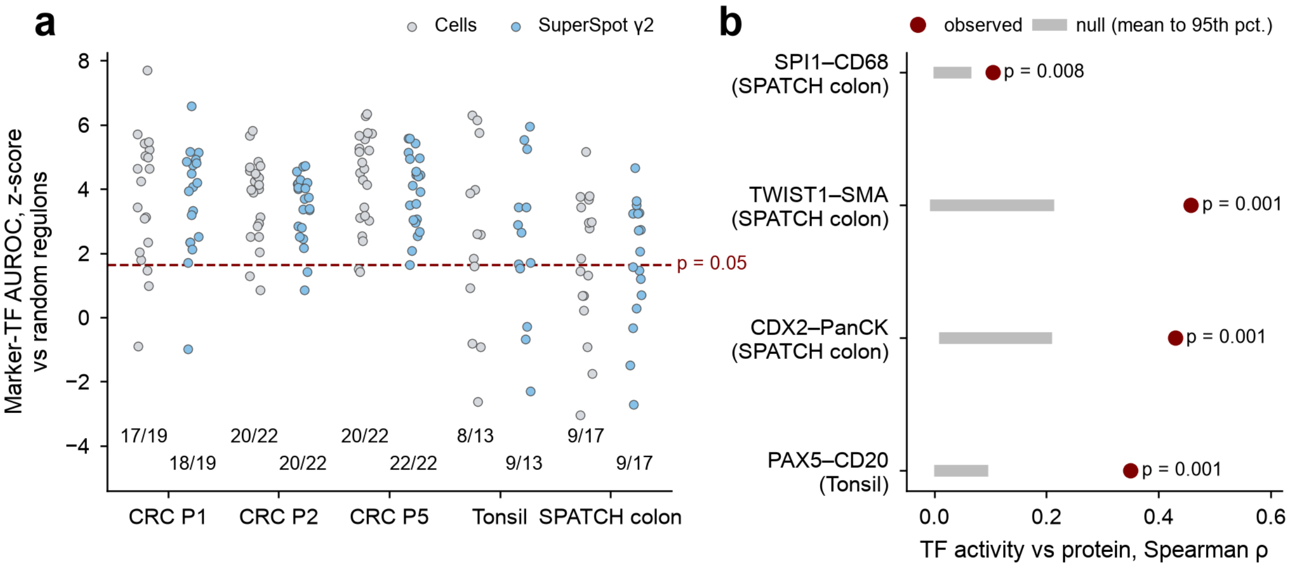


**Fig. S10. Real regulons beat random gene sets.** For each marker TF, its CollecTRI weights were assigned to random expressed genes 1,000 times and ULM was recomputed exactly as in hdbench. (a) z-score of the observed AUROC (TF activity for its expected cell type) against this null, for ENACT +4 µm cells (grey) and SuperSpot $\gamma = 2$ metaspots (light blue); dashed line, $p = 0.05$; numbers give the TFs with permutation $p < 0.05$. (b) Spearman $\rho$ of TF activity with protein (maroon) against the null (grey bar, mean to 95th percentile), single cells. In CRC, 57 of 63 marker TFs (cells) and 60 of 63 (SuperSpot $\gamma = 2$) beat random regulons, and all four TF–protein pairs do ($p \leq 0.008$). T-cell TFs in tonsil sit at the null, so their failure reflects sparse T-cell transcripts at this depth, not the scoring method. Values are in Table S5. Related to Section 3.3.

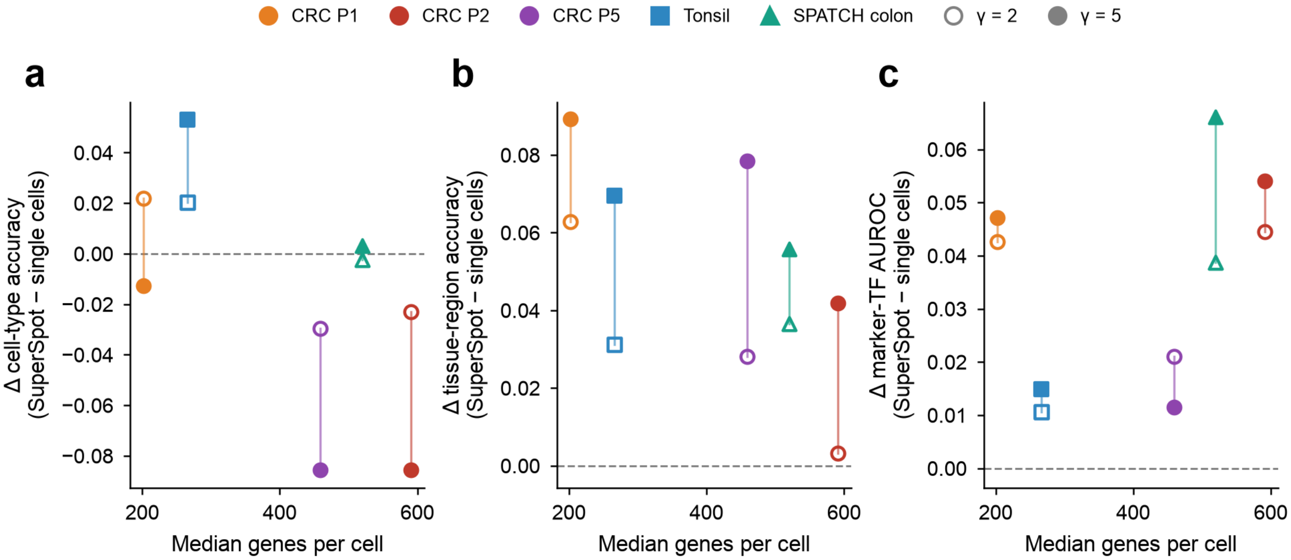


**Fig. S11. How much pooling helps depends on how many genes a cell captures.** Five whole Visium HD slides; ENACT +4 µm cells pooled into SuperSpot metaspots (open symbols, $\gamma = 2$; filled, $\gamma = 5$; a line joins the two). x, median genes per single cell. y, change against single cells (a, b in pp, axes in fractions, 0.01 = 1 pp; c as ΔAUROC) in (a) balanced accuracy of predicting the cell type (CRC: 10x RCTD [4]; tonsil: same-section IF class; SPATCH: CODEX cell type), (b) balanced accuracy of predicting the tissue region (CRC P2: pathologist; P1 and P5: RCTD compartments; tonsil: IF regions; SPATCH: CODEX niches) and (c) median marker-TF AUROC. Pooling improves region-level and marker-TF readouts on every slide. It costs cell-type resolution in the deeper CRC slides (P2 and P5, about 450–600 genes), much less in the shallow CRC P1 (about 200 genes), and helps in the shallow tonsil. References differ between tissues, so cross-tissue comparisons are indicative only; Fig. S12 tests depth within one slide. Related to Fig. 4e.

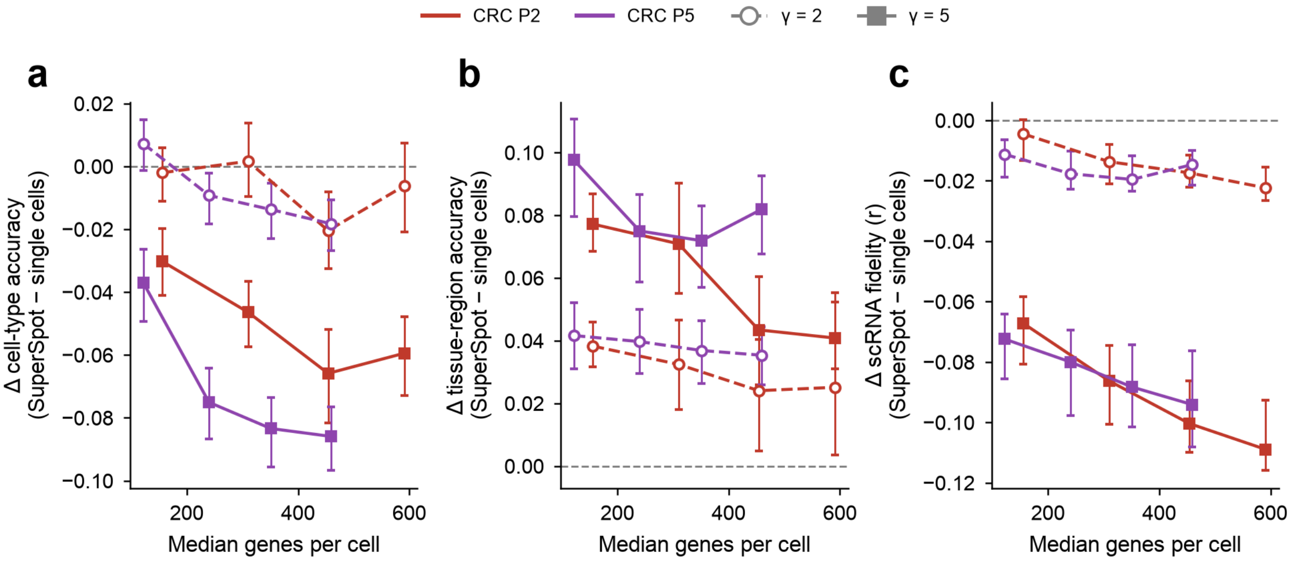


**Fig. S12. Thinning the reads of one slide shows that depth sets how much pooling helps.** CRC P2 and P5 were re-run with 25%, 50% and 75% of their UMIs (binomial thinning; same H&E nuclei and same ENACT +4 µm cells) and compared with the full data (rightmost point). y, SuperSpot metaspots minus single cells (dashed, open: $\gamma = 2$; solid: $\gamma = 5$; a, b in pp, axes in fractions, 0.01 = 1 pp; c as $\Delta r$) for (a) balanced accuracy of predicting the RCTD cell type from TF activity, (b) balanced accuracy of predicting the tissue region (P2: pathologist; P5: RCTD compartments) and (c) Pearson r of cell-type TF profiles with the matched Chromium Flex single-cell RNA. Error bars, 95% spatial-block bootstrap intervals (500 µm blocks, 1,000 resamples, the same draws for both members of each difference). As depth rises from 25% to 75% of reads (122 to 351 genes per cell in P5; 156 to 454 in P2), $\gamma = 5$ pooling costs about twice as much cell-type accuracy (P5: −3.7 pp at 25% of reads, −8.3 pp at 75% and −8.6 pp at full depth; P2: −3.0 to −6.6 pp, levelling off at −5.9 pp at full depth; 57% and 49% smaller cost at 25% of reads) and more single-cell RNA fidelity, while $\gamma = 2$ is free or nearly free at the lowest depth. Values are in Table S6. Related to Fig. 4b–d.

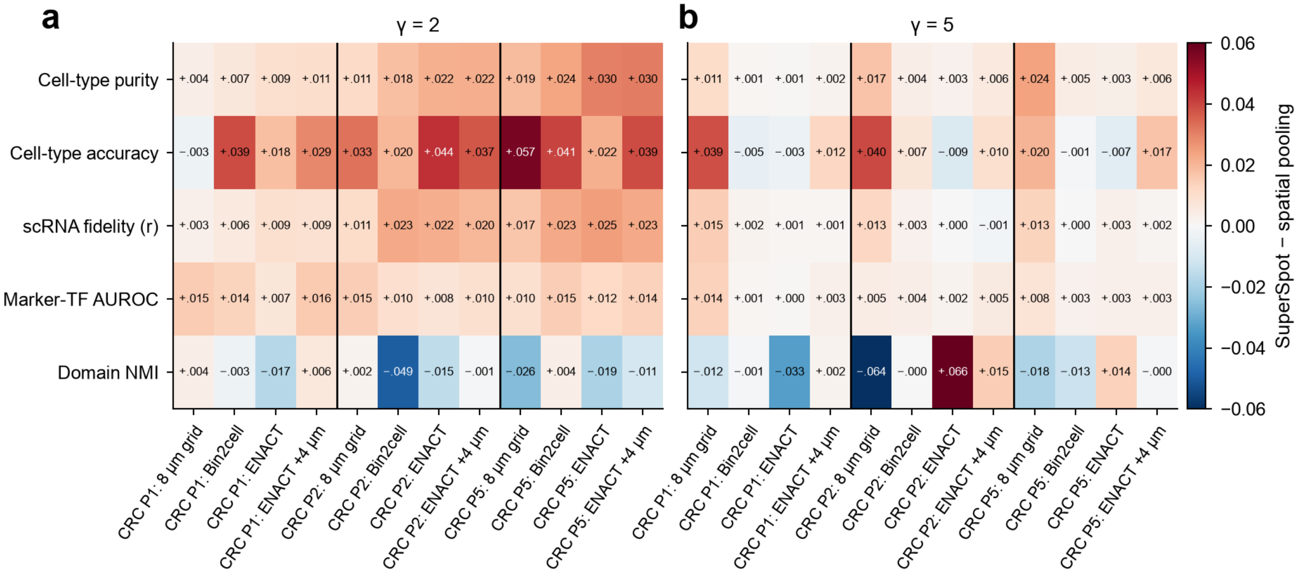


**Fig. S13. SuperSpot versus spatial pooling in every patient and reconstruction strategy.** Each cell is SuperSpot minus spatial pooling at the same $\gamma$ (and so the same mean metaspot size) for one whole slide (CRC P1, P2 and P5) and one strategy; (a) $\gamma = 2$, (b) $\gamma = 5$. Rows: metaspot cell-type purity (RCTD labels); balanced accuracy of predicting the cell type from TF activity (spatial-block cross-validation); Pearson r of cell-type TF profiles with the matched Chromium Flex single-cell RNA; median marker-TF AUROC; and NMI of Leiden domains with the reference regions. Red, SuperSpot better. Purity and cell-type accuracy are in pp (cells show fractions, 0.01 = 1 pp); fidelity is $\Delta$r, marker-TF signal $\Delta$AUROC and domains $\Delta$NMI. At $\gamma = 2$, purity and single-cell RNA fidelity favour SuperSpot in all 12 patient × strategy combinations and cell-type accuracy in 11 of 12 (P1, 8 µm grid: −0.3 pp). P5 shows the largest gains, and gains shrink at $\gamma = 5$. Domain NMI is not consistently changed. Related to Fig. 5a.

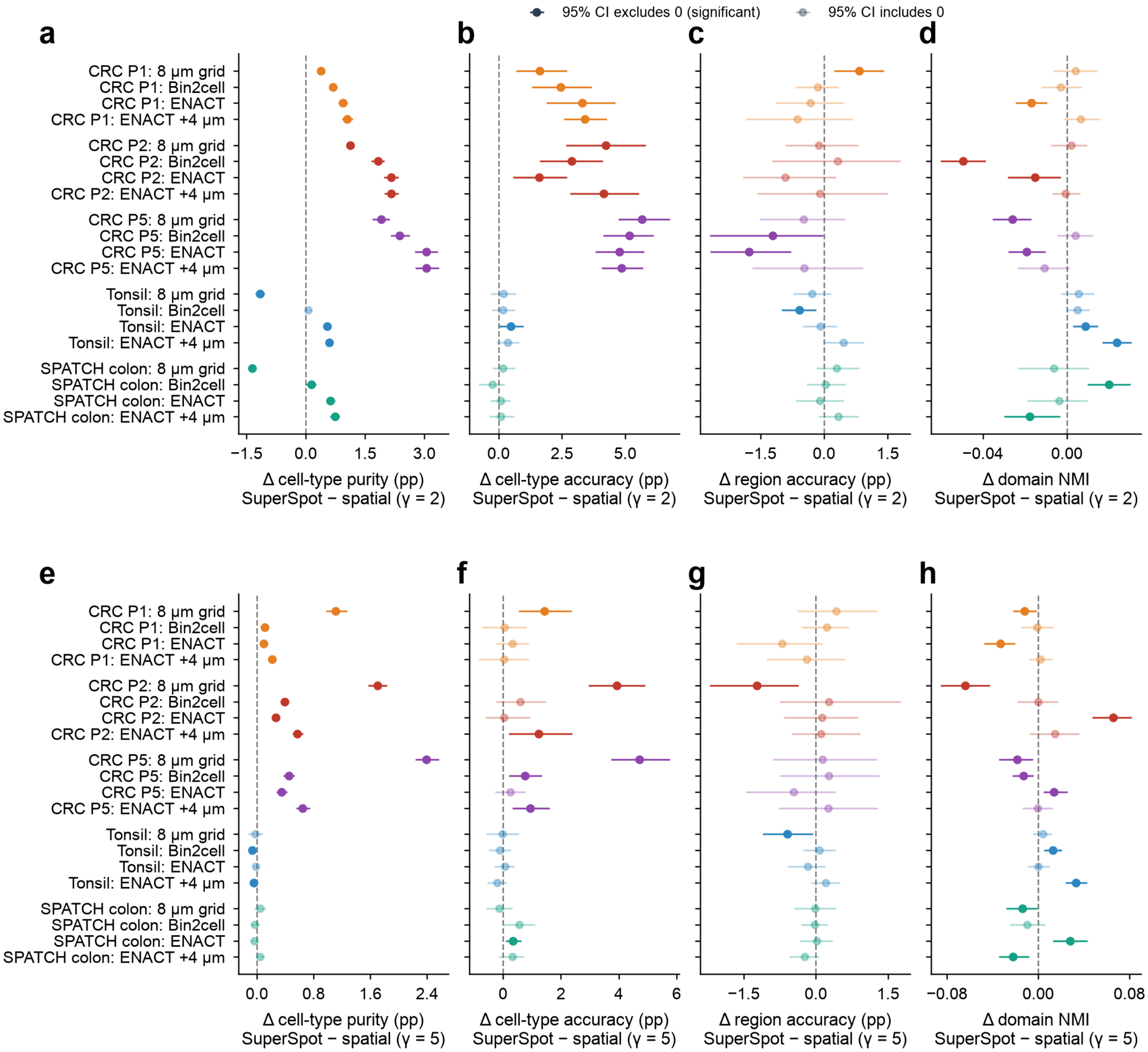


**Fig. S14. SuperSpot versus spatial pooling with 95% intervals.** SuperSpot minus spatial pooling at the same mean metaspot size, $\gamma = 2$ (a–d) and $\gamma = 5$ (e–h), for every slide and reconstruction strategy: (a, e) metaspot cell-type purity, (b, f) cell-type accuracy and (c, g) tissue-region accuracy from TF activity, all in pp, and (d, h) domain agreement as ΔNMI. Error bars, spatial-block bootstrap (500 µm blocks, 1,000 resamples, paired draws); solid symbols, 95% CI excludes 0 (significant); faded symbols, 95% CI includes 0. In the CRC slides SuperSpot gives purer metaspots (up to +3 pp) and better cell-type prediction from TF activity (up to +6 pp), with 35 of 36 colorectal intervals above zero; in tonsil and SPATCH the differences are near zero, and domain agreement is not improved. At $\gamma = 5$, SuperSpot still gives purer metaspots for every colorectal slide and strategy, but its cell-type gain is smaller and clearest for the 8 µm grid (up to about +5 pp). Values are in Table S4. Related to Fig. 5a.

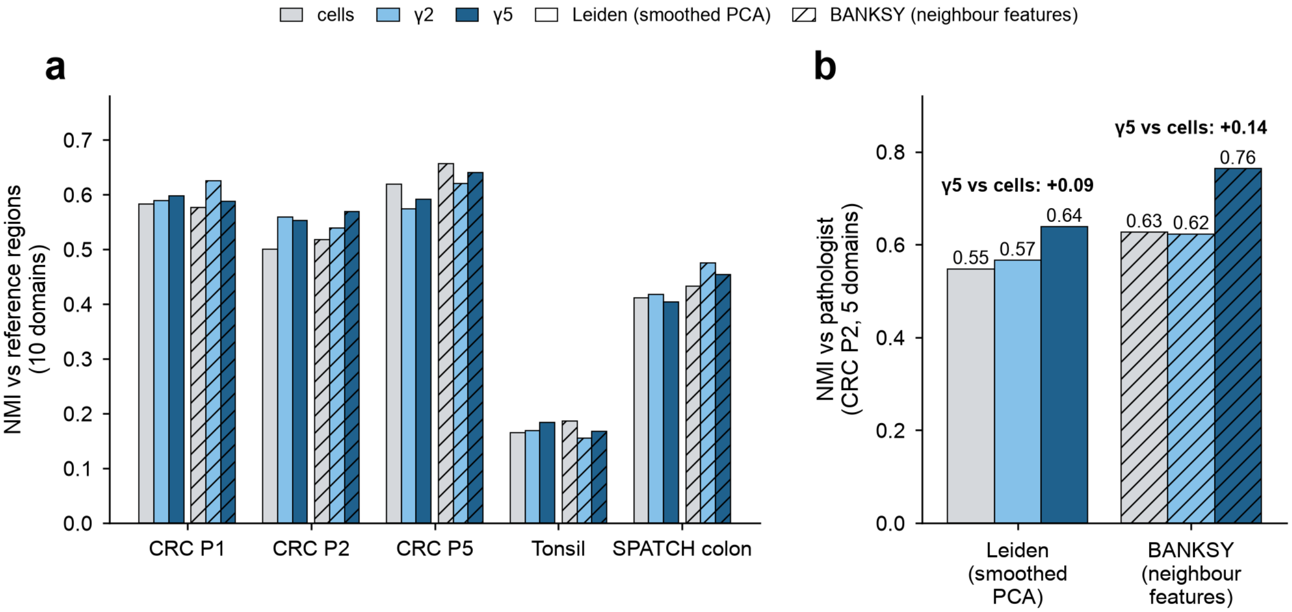



**Fig. S15. An external domain method, BANKSY, also gains from metaspots.** Domains from the hdbench default, Leiden (smoothed PCA), that is Leiden on neighbourhood-smoothed expression PCA (plain bars), and from BANKSY (neighbour features) [13], which clusters each cell on its own expression plus that of its neighbours (pybanksy 1.3.5; $\lambda = 0.8$, 15 neighbours, max_m = 1, 20 PCs, Leiden on a 50-neighbour graph; hatched bars). Each method was run on ENACT +4 µm cells (grey), SuperSpot $\gamma = 2$ (light blue) and $\gamma = 5$ metaspots (dark blue). (a) Ten domains on every whole slide; NMI against the pathologist annotation (P2), RCTD compartments (P1, P5), same-section IF regions (tonsil) and CODEX niches (SPATCH). (b) CRC P2 with as many domains as pathologist classes; the $\gamma = 5$ gain over single cells is given above each method (+0.09 for Leiden, +0.14 for BANKSY). The point is the gain from $\gamma = 5$ within each method, not a ranking of the methods: both gain from metaspots, and BANKSY on SuperSpot $\gamma = 5$ agrees best with the pathologist (NMI 0.76 vs 0.63 on single cells, +21%). Values are in Table S7. Related to Fig. 5b–c.

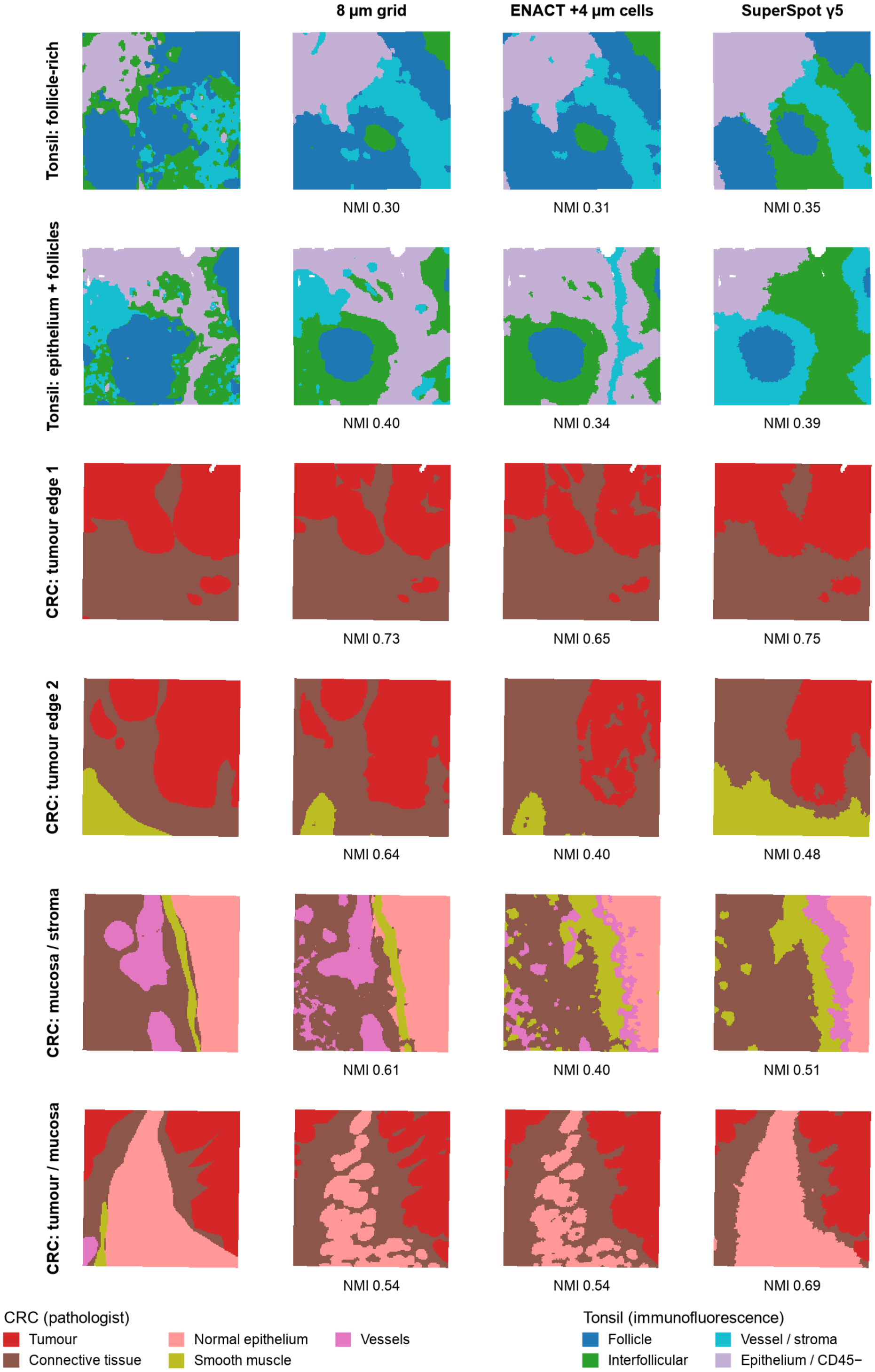


**Fig. S16. Spatial domains against reference regions in every multi-region window.** Rows: two tonsil windows (reference: regions from same-section immunofluorescence) and four CRC P2 windows (reference: pathologist annotation [24]). Columns: the reference map (named by the legends below), then Leiden (smoothed PCA) domains for the 8 μm grid, ENACT +4 μm cells and SuperSpot $\gamma = 5$ metaspots. Each map was run with as many domains as reference regions ($\geq 2\%$ of bins) and coloured by its best-matching region (Hungarian assignment); NMI against the reference is given under each map. In these 1.2 mm windows the 8 μm grid often matches coarse regions as well as or better than cells, while SuperSpot $\gamma = 5$ gives the smoothest maps and the most accurate ones in 3 of 6 windows. Related to Fig. 5.

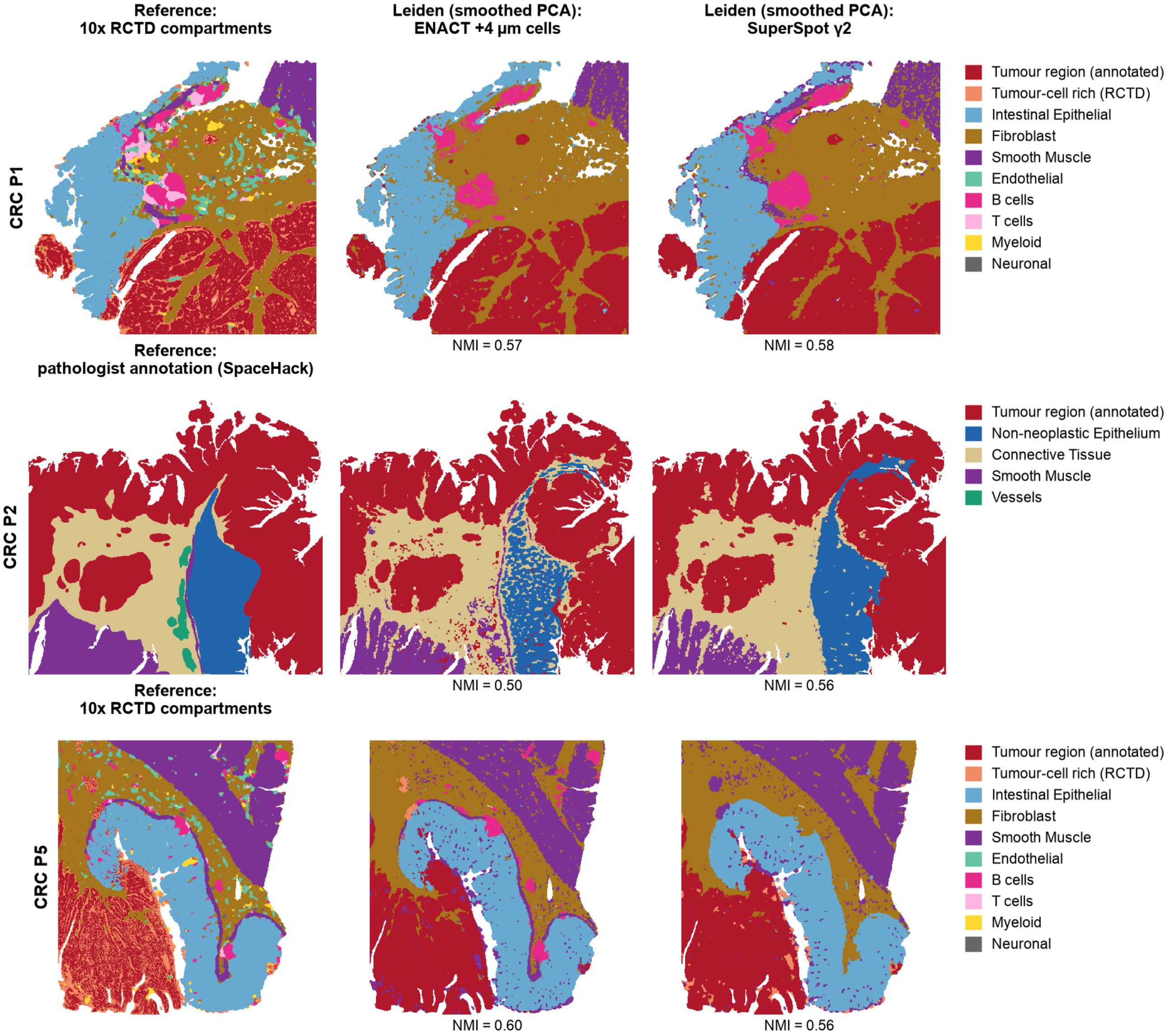


**Fig. S17. Whole-slide spatial domains in three colorectal tumours.** Left, reference regions: the pathologist annotation for P2 [24]; for P1 and P5, which have no pathologist annotation, compartments derived from 10x’s RCTD deconvolution. For P1 and P5, ’Tumour region’ is 10x’s annotated tumour area and the other compartments are the majority RCTD cell type within 50 µm. Middle and right, ten Leiden (smoothed PCA) domains on ENACT +4 µm cells and on SuperSpot $\gamma = 2$ metaspots; each domain is coloured by the reference region holding most of its bins, so several domains can share a colour. NMI against the reference is given under each map. In every patient the domains recover the tumour, epithelium, stroma and muscle layers. The RCTD-derived references for P1 and P5 come from the same RNA as the domains, so only P2 is an independent test. In P2, SuperSpot recovers the non-neoplastic mucosa as one clean domain, whereas single cells split it into epithelium and stroma. Related to Fig. 5.

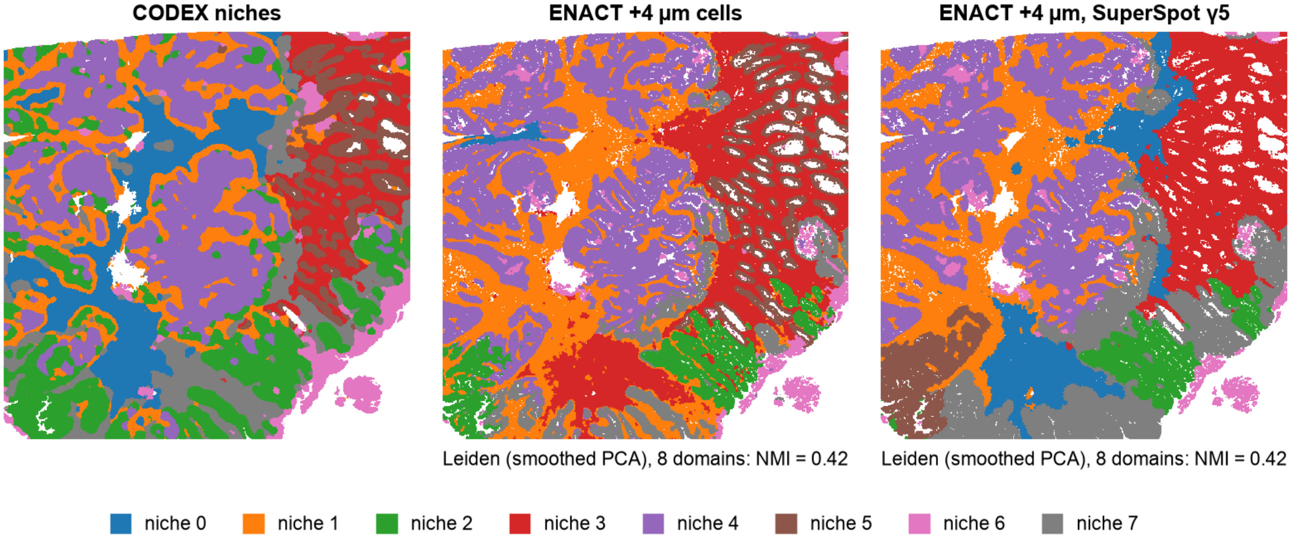



**Fig. S18. SPATCH colon whole slide: spatial domains against CODEX niches.** Left, the eight cellular niches from adjacent-section CODEX [23]. Middle and right, Leiden (smoothed PCA) domains on ENACT +4 µm cells and on SuperSpot $\gamma = 5$ metaspots, re-run with as many domains as CODEX niches (8) and coloured by their best-matching niche (Hungarian assignment). Both reach NMI 0.42; metaspots give more contiguous domains. Related to Fig. 5.

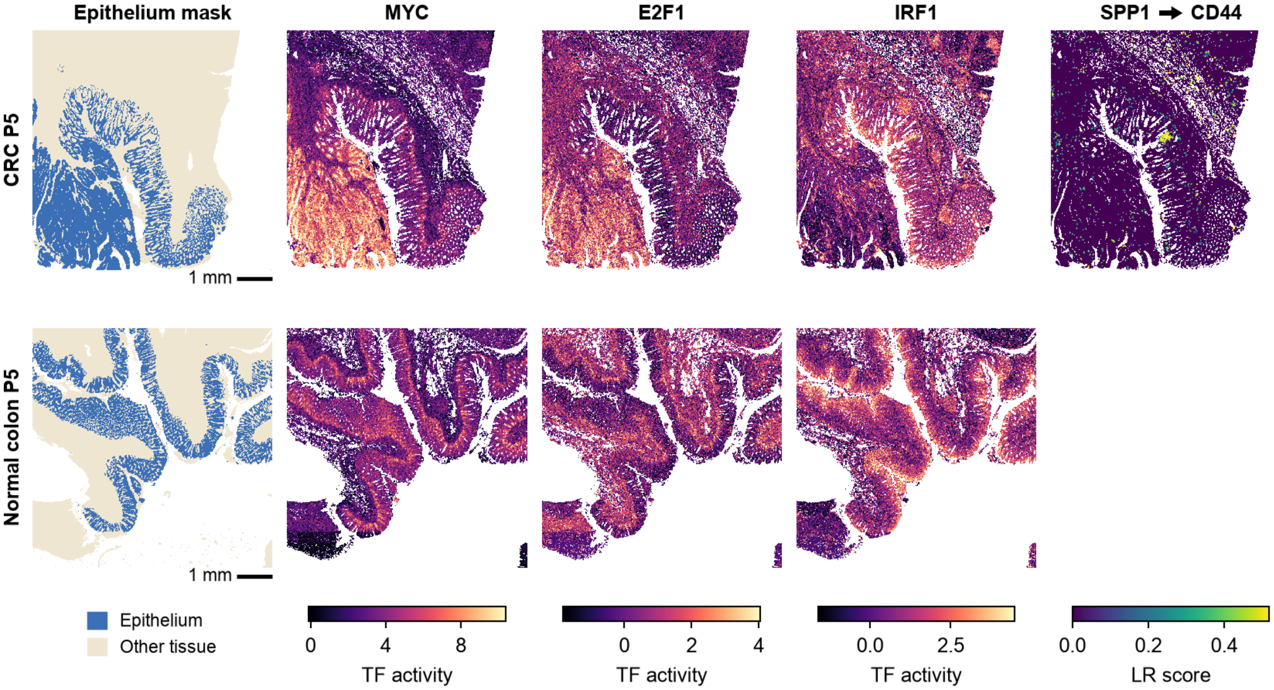



**Fig. S19. Same-patient tumour and normal colon (patient P5), whole slides.** Left, epithelium mask (blue, epithelium; beige, other tissue; 8 µm bins whose smoothed EPCAM/KRT8/KRT20/CDH17 score exceeds an Otsu threshold; the definition used for the edge profiles). Other columns: TF activity on SuperSpot $\gamma = 2$ metaspots built from ENACT +4 µm cells, and the local SPP1→CD44 score. Each column has one colour scale shared by tumour and normal (2nd–99th percentile of both). MYC and E2F1 are high throughout the tumour epithelium but low in normal crypts (epithelial means at cell level: MYC 5.1 vs 3.3; E2F1 0.76 vs −0.10). IRF1 is also high in normal surface epithelium, so it is not tumour-specific. SPP1→CD44 is scored in the tumour; the normal-colon panel is left blank because the ligand and receptor are detected too sparsely in normal colon to score. Scale bars, 1 mm. Related to Fig. 6a.

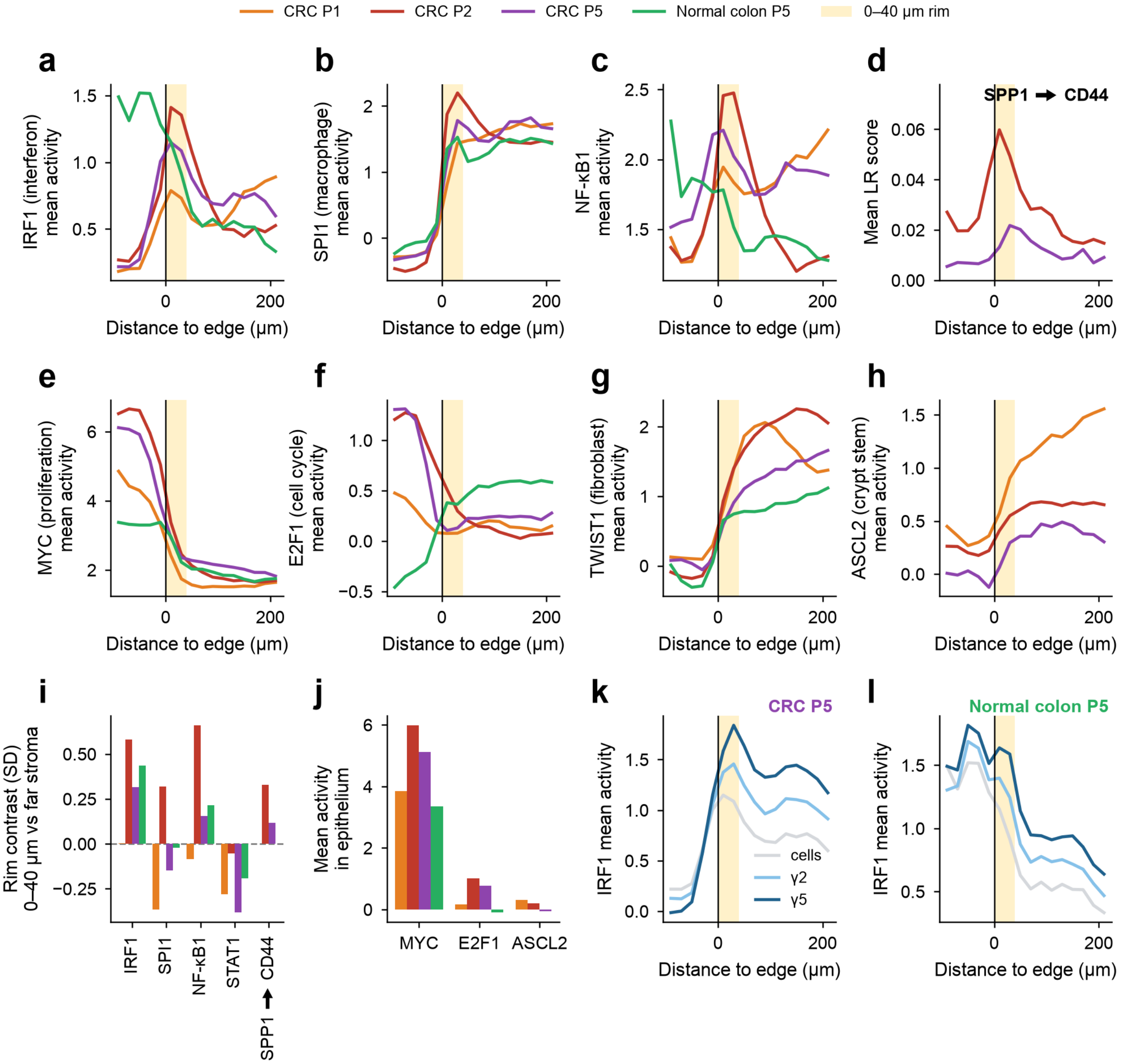


**Fig. S20. Tumour versus matched normal colon across the epithelial edge.** One epithelial-edge definition is applied to four slides from the same 10x study: colorectal tumours P1, P2 and P5 and normal colon from patient P5, a same-patient tumour–normal pair. Epithelium is the set of 8 µm bins with a high smoothed EPCAM/KRT8/KRT20/CDH17 score; distance is signed, negative inside epithelium. (a–h) Mean TF activity (ENACT +4 µm cells) or local ligand–receptor score against distance to the epithelial edge: (a) IRF1, (b) SPI1, (c) NF-κB1, (d) SPP1→CD44, (e) MYC, (f) E2F1, (g) TWIST1, (h) ASCL2; shaded, 0–40 µm rim. (i) Rim contrast (0–40 µm minus far stroma, in SD) for inflammatory and myeloid features. (j) Mean activity of tumour and stem programmes inside epithelium. (k, l) IRF1 profile for single cells (grey) and SuperSpot $\gamma = 2$ (light blue) and $\gamma = 5$ metaspots (dark blue) in tumour P5 and normal colon P5. SPP1→CD44 is testable only in tumours P2 and P5 (too sparse in P1 and normal colon). In normal colon IRF1 is high inside the epithelium and falls into the lamina propria, with no outer peak. Toroidal-shift permutation tests (1,000 shifts; Table S8) show that raised IRF1 and NF-κB1 activity next to the epithelium also occurs in normal colon ($p = 0.001$), whereas the SPI1 rim and SPP1→CD44 are tumour-specific: SPI1 $p = 0.016$ and SPP1→CD44 $p = 0.001$ in P2, SPP1→CD44 $p = 0.038$ in P5, and none significant in P1 or normal colon. Related to Fig. 6b, d.

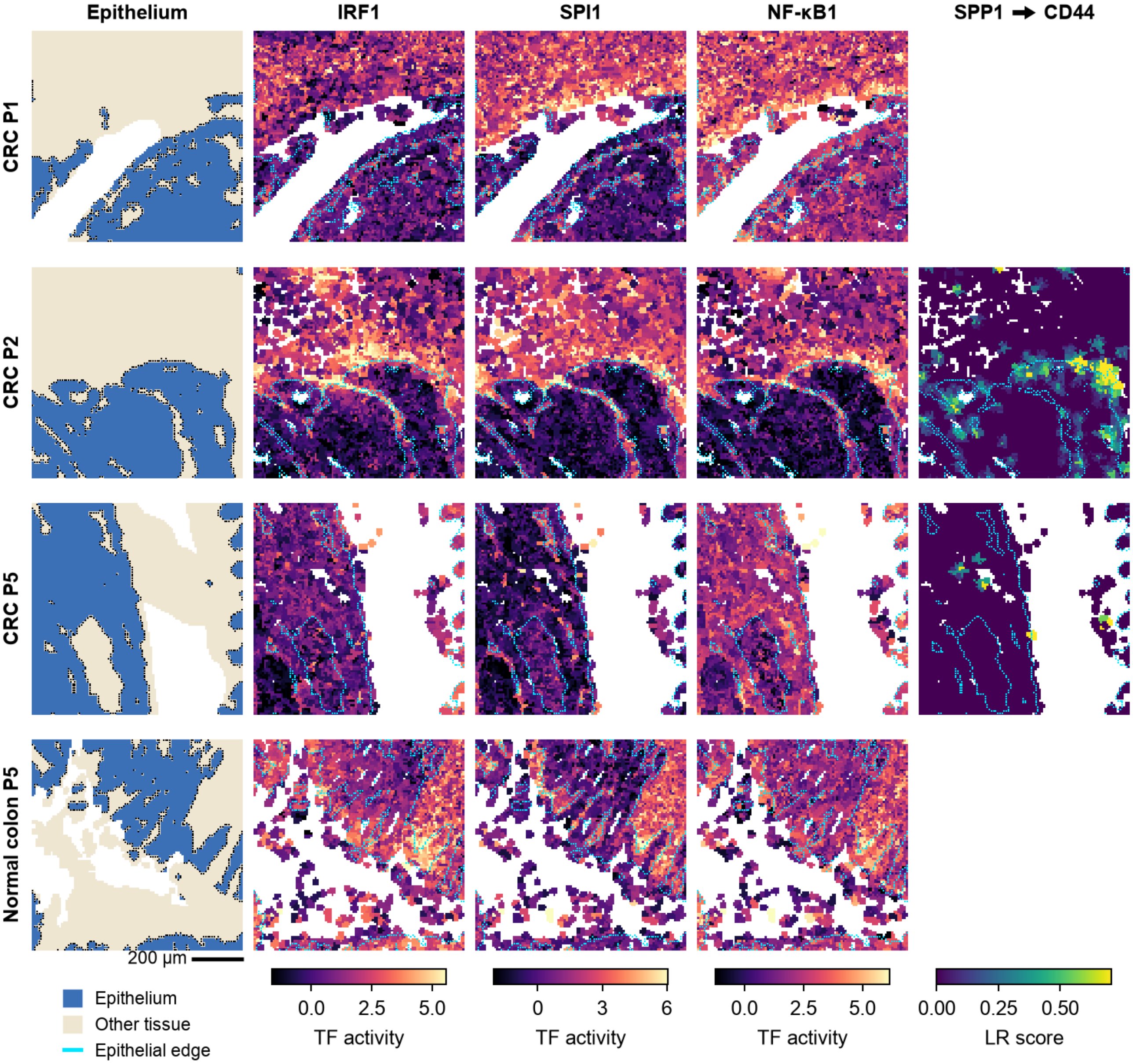



**Fig. S21. The epithelial edge in four slides.** One 0.8 × 0.8 mm field per slide, chosen automatically as the field with the simplest epithelium–stroma boundary (fewest edge bins among fields with 35–65% epithelium; no feature values were used in the choice). Rows: CRC P1, P2 and P5 and normal colon P5. Columns: epithelium mask (blue, epithelium; beige, other tissue); IRF1, SPI1 and NF-κB1 activity and the local SPP1→CD44 score on SuperSpot $\gamma = 2$ metaspots (ENACT +4 µm cells); cyan line, first stromal bins outside the epithelium. Colour scales are shared across the four slides. The SPP1→CD44 panels for P1 and normal colon are left blank because the ligand and receptor are detected too sparsely there to score. The quantitative whole-slide comparison is in Fig. 6b, d and Fig. S20. Scale bar, 200 µm. Related to Fig. 6c.

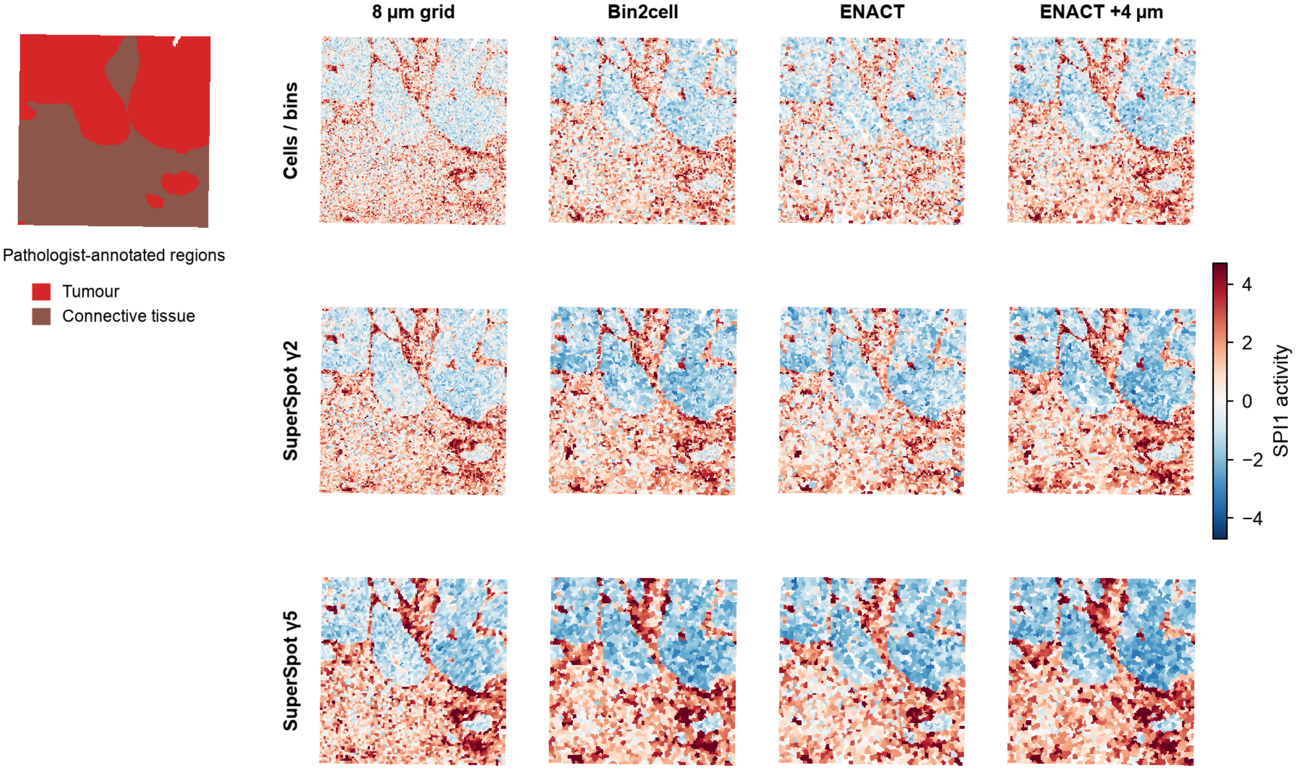



**Fig. S22. CRC P2 tumour-edge window: SPI1 activity.** Layout as in Fig. S7. Activity of the macrophage TF SPI1 (PU.1) concentrates in the stroma along the tumour boundary. Related to Fig. 6.

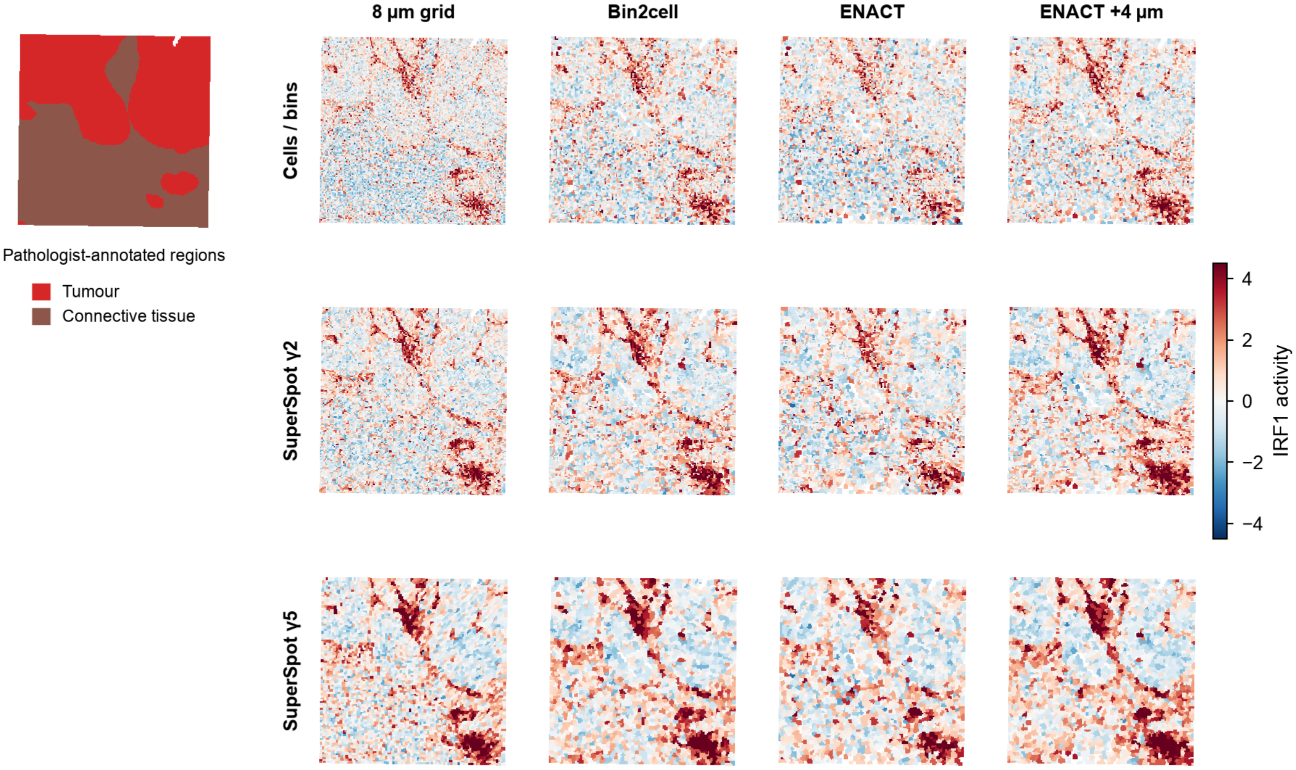


**Fig. S23. CRC P2 tumour-edge window: IRF1 activity.** Layout as in Fig. S7. IRF1 activity rises along the tumour boundary; the rim is sharpest for single cells and SuperSpot $\gamma = 2$. Related to Fig. 6.

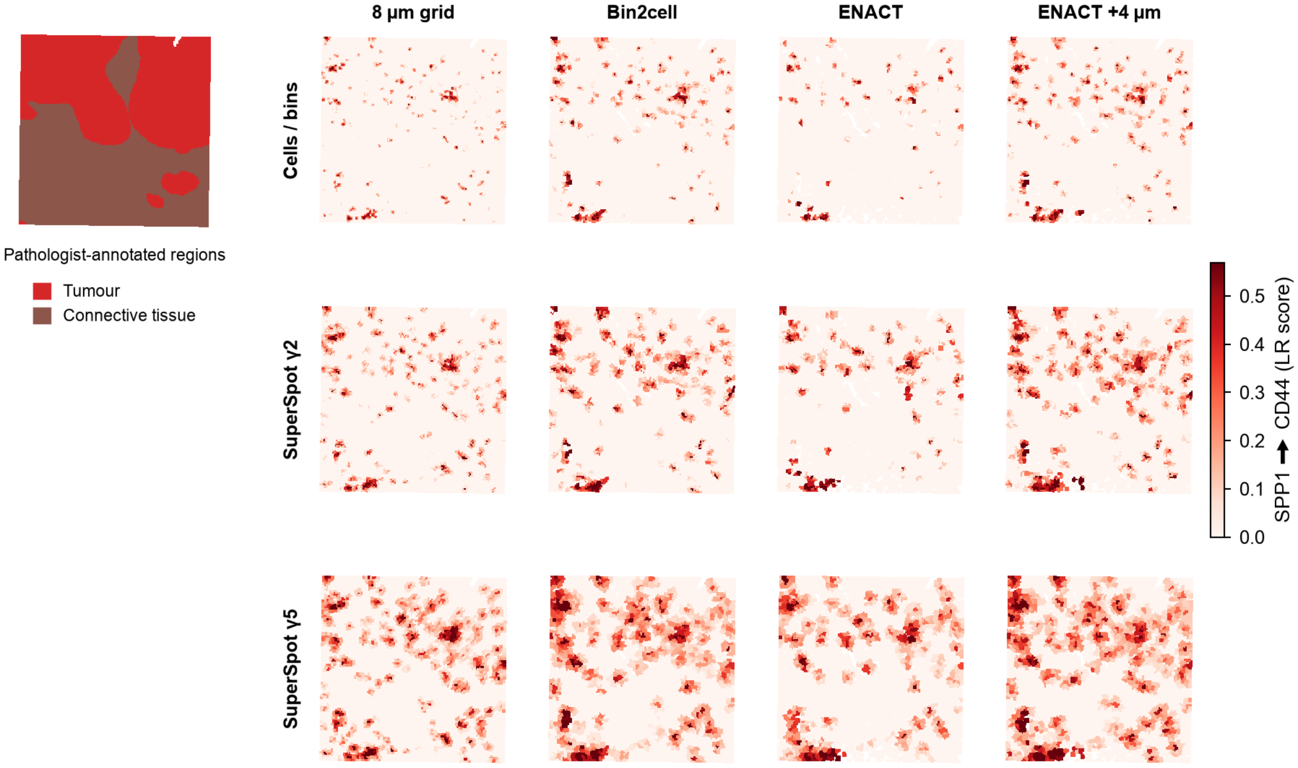



**Fig. S24. CRC P2 tumour-edge window: SPP1→CD44.** Layout as in Fig. S7, showing the local SPP1→CD44 ligand–receptor score. The signal concentrates at the tumour boundary, the site of SPP1+ macrophages in colorectal cancer [25, 32]. Related to Fig. 6.

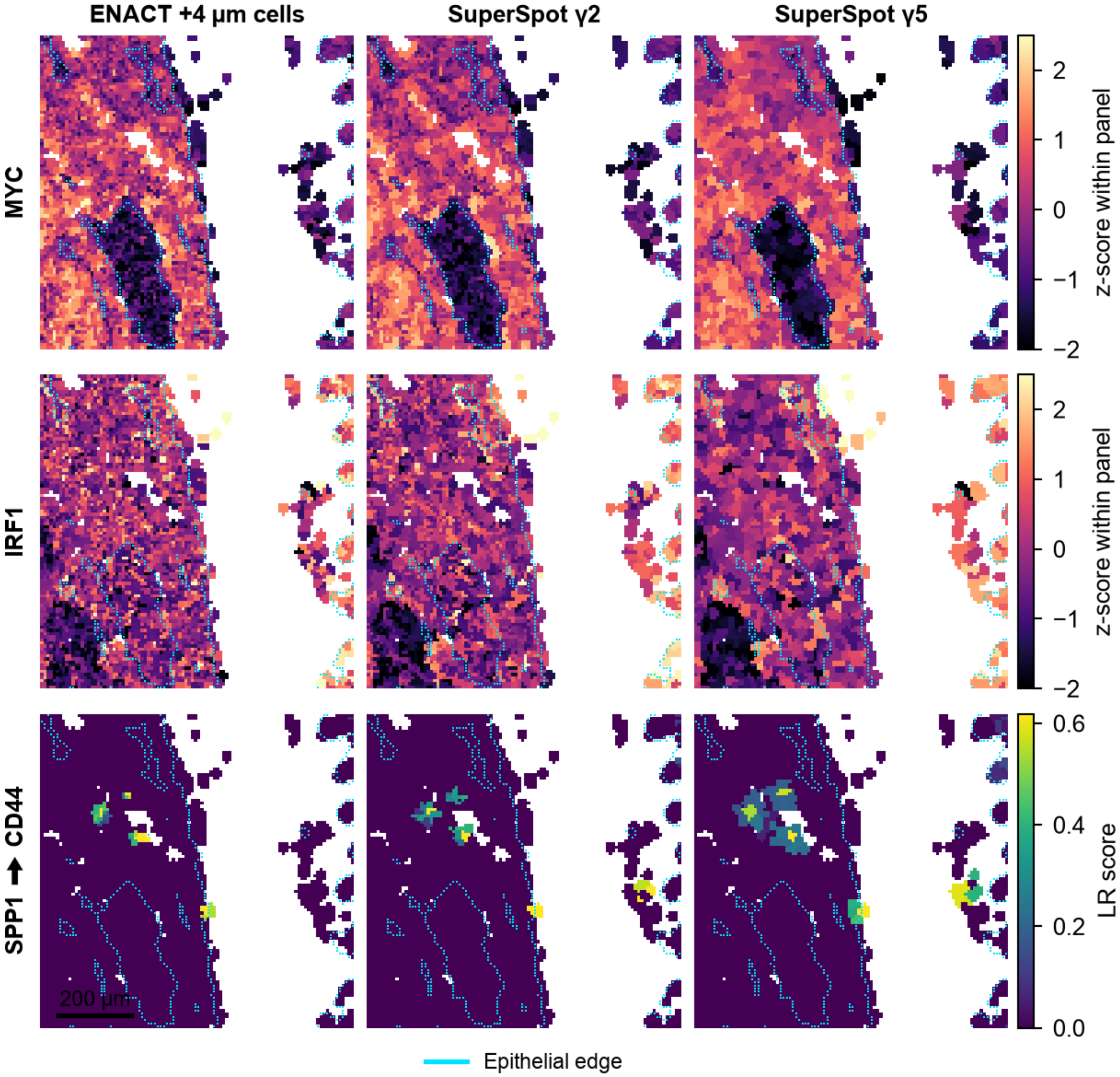


**Fig. S25. Effect of SuperSpot graining in tumour P5.** The P5 field from Fig. S21. Rows: MYC and IRF1 activity and the local SPP1→CD44 score. Columns: single ENACT +4 µm cells, SuperSpot $\gamma = 2$ and $\gamma = 5$ metaspots; cyan, epithelial edge. TF activities are z-scored within each panel, because ULM scores grow with the sequencing depth of each unit; the SPP1→CD44 score is shown on its own 0–1 scale, shared by the three columns. Metaspots remove the salt-and-pepper dropout noise of single cells while keeping the epithelium–stroma boundary sharp at $\gamma = 2$; at $\gamma = 5$ thin structures start to blur, in line with the smaller gains at $\gamma = 5$ in Fig. S1. Scale bar, 200 µm. Related to Fig. 6.

### Supplementary tables

Table S1 is shown below. Tables S2–S8 are provided as Supplementary Data in the Excel file Supplementary_Tables.xlsx, one sheet per table; their captions follow.

#### Table S1. Datasets and orthogonal references

| Slide | Tissue | Source | Orthogonal reference |
| --- | --- | --- | --- |
| CRC P2 | Colorectal adenocarcinoma, FFPE | 10x Genomics colorectal atlas [1] | Pathologist annotation [24]; RCTD; Chromium Flex scRNA (GSE280318) |
| CRC P1 | Colorectal adenocarcinoma, FFPE | 10x Genomics colorectal atlas [1] | RCTD compartments; Chromium Flex scRNA |
| CRC P5 | Colorectal adenocarcinoma, FFPE | 10x Genomics colorectal atlas [1] | RCTD compartments; Chromium Flex scRNA |
| Normal P5 | Normal colon, same patient as CRC P5 | 10x Genomics colorectal atlas [1] | Epithelial-edge analysis only |
| Tonsil | Human tonsil, fresh frozen | 10x Genomics dataset with same-section IF | IF: CD20, CD45, αSMA, DAPI |
| SPATCH colon | Colon adenocarcinoma, FFPE | SPATCH [23] | Adjacent-section 16-plex CODEX and niches; 7,052 hand-drawn nuclei |

#### Table S2. StarDist threshold and expansion against hand-drawn nuclei

Nucleus detection in the five hand-annotated 500 µm SPATCH fields at probability thresholds 0.01, 0.1, 0.3, 0.5 and 0.692 (model default) and nuclear expansion of 0, 2 and 4 µm (75 rows). Columns: field, threshold, expansion, numbers of drawn and predicted nuclei, mean IoU of matched pairs, and precision, recall and F1 at IoU $\geq 0.5$ and $\geq 0.3$. Source of Fig. 2a–b.

#### Table S3. Benchmark metrics for all 100 configurations, with 95% intervals

One row per slide × strategy × unit set (100 rows; five slides, four strategies, five unit sets). Columns: number of units and median genes per unit; balanced accuracy of predicting the cell type and the tissue region from TF activity; median marker-TF AUROC; Pearson $r$ with matched single-cell RNA (CRC only); domain NMI and ARI; rim contrast for NF-κB1, IRF1, STAT1, SPI1 and SPP1→CD44; metaspot cell-type and region purity; PAX5–CD20 Spearman $\rho$ and ligand–receptor AUROC for IF follicles (CXCL13→CXCR5, CCL19→CCR7, CCL21→CCR7; tonsil only). Balanced accuracies and purities are stored as fractions (0–1). Empty cells mark metrics that do not apply to a slide or unit set. Paired lo and hi columns give the 95% spatial-block bootstrap interval for six metrics: TF → cell type, TF → region, domain NMI, single-cell RNA fidelity, metaspot purity and PAX5–CD20 $\rho$. The two balanced accuracies have a separate _boot column, because the bootstrap re-estimates them on a fixed sample of bins.

#### Table S4. Paired differences with 95% intervals

Paired differences with intervals from the same bootstrap draws for both members (689 rows). Comparisons: SuperSpot vs spatial pooling at $\gamma = 2$ and $\gamma = 5$; SuperSpot $\gamma = 2$ and $\gamma = 5$ vs single cells; and ENACT +4 µm vs each other strategy. Columns: slide, comparison, the two arm/set pairs, metric, difference (delta; a fraction for balanced accuracy and purity, so ×100 gives pp; $\Delta r$ and $\Delta$NMI as raw differences), lo, hi, whether the interval excludes zero, and bootstrap $p$. Source of Fig. 5a and Fig. S14.

#### Table S5. Regulon permutation tests

Observed statistic of each marker TF against 1,000 random regulons with the same weights (194 rows): AUROC for the expected cell type (CRC slides and tonsil) or Spearman $\rho$ with protein. Columns: unit set, cell type, TF, number of targets, statistic, observed value, null mean, SD and 95th percentile, z-score, permutation $p$ and slide. Source of Fig. S10.

#### Table S6. Read-thinning results

Pooling effects after binomial thinning of CRC P2 and P5 to 25, 50, 75 and 100% of UMIs (64 rows). Columns: slide, fraction of reads, median genes per cell, $\gamma$, metric, difference (metaspots minus single cells; ×100 gives pp for balanced accuracy; $\Delta r$ for fidelity; $\Delta$NMI for domains), lo, hi. Source of Fig. 4 and Fig. S12.

#### Table S7. BANKSY and hdbench domains

NMI and ARI of BANKSY and hdbench Leiden domains against the reference regions for single cells and SuperSpot $\gamma = 2$ and $\gamma = 5$ on every slide, with ten domains or as many as reference classes (48 rows). Columns: slide, set, method, target and obtained number of domains, NMI, ARI and run time (s). Source of Fig. 5b–c and Fig. S15.

#### Table S8. Epithelial-rim permutation tests

Rim contrast of IRF1, SPI1, NF-κB1, RELA and SPP1→CD44 for tumours P1, P2 and P5 and normal colon P5, on single cells and SuperSpot $\gamma = 2$ (36 rows). Columns: sample, set, feature, observed rim contrast, mean and 95th percentile of 1,000 toroidal shifts, z-score and permutation p. Source of Fig. 6d and Fig. S20.
